# CO_2_-induced chloroplast movements across land plants and their diversity in light dependence

**DOI:** 10.64898/2026.12.02.770932

**Authors:** Taichi Sugiyama, Yuuki Sakai, Shingo Takagi, Ichiro Terashima

**Affiliations:** Department of Biological Science, School of Science, The University of Tokyo, Tokyo, 113-0033, Japan; Laboratory for Chemistry and Life Science, Institute of Integrated Research, Institute of Science Tokyo, Yokohama, 226-8501, Japan; Graduate School of Science, Kobe University, Kobe, 657-8501, Japan; Department of Biological Sciences, Graduate School of Science, Osaka University, Toyonaka, 560-0043, Japan; Institute of Molecular Biology, National Chung Hsing University, Taichung City, 40227, Taiwan

**Author notes:** Corresponding authors: Taichi Sugiyama and Ichiro Terashima. Deceased on 28 October 2023 (Shingo Takagi). addresses: Taichi Sugiyama, Ichiro Terashima, Yuuki Sakai.

**Keywords:** *Adiantum capillus-veneris*, Bryophytes, Chloroplast movements, CO_2_ availability, CO_2_ conductance, CO_2_ response, *Commelina benghalensis*, Land plant diversity, Light dependence, *Marchantia polymorpha*, Photorelocation, *Physcomitrium patens*

## Abstract

CO_2_-induced chloroplast movements could facilitate photosynthetic CO_2_ acquisition, yet direct experimental evidence for such movements is limited. We previously demonstrated CO_2_-tactic chloroplast movement in a moss (*Physcomitrium patens*), but this phenomenon has not been reported in other land plant lineages. Here, we investigated whether CO_2_-induced chloroplast movements occur in other land plant lineages and how their dependence on light differs among species. We demonstrate CO_2_-induced chloroplast movements in one-cell-layered photosynthetic tissues of a liverwort (*Marchantia polymorpha*) and a fern (*Adiantum capillus-veneris*), and in isolated leaf mesophyll cells of an angiosperm (*Commelina benghalensis*). Interestingly, the light dependence of CO_2_-induced chloroplast movement differed among species. In *P. patens*, CO_2_-tactic movement occurred only in the light, and the response in red light was suppressed by simultaneous far-red illumination. In contrast, *M. polymorpha* exhibited CO_2_-tactic movement both in the light and in the dark, and the response in red light was unaffected by additional far-red light. In *A. capillus-veneris*, CO_2_-tactic movement was not detected under constant low light but became apparent only after a preceding high light-induced avoidance response. Time-lapse microscopy of isolated mesophyll cells of *C. benghalensis* placed on transparent gel and illuminated from below showed that CO_2_ supply induced chloroplast movement toward the observer-facing cell surface exposed to CO_2_, whereas CO_2_ removal promoted peripheral positioning in white light but not in red light. Elevated CO_2_ suppressed the light-avoidance response and enhanced the light-accumulation response. Taken together, these findings indicate that CO_2_-induced chloroplast movement occurs across diverse land plant lineages but exhibits substantial diversity in its light dependence. This diversity may reflect adaptation or acclimation to the distinct CO_2_ environments experienced in different land plant habitats and tissue organization, as well as other species-specific factors, although only a limited number of species were examined.

**Main Conclusion:** CO_2_-induced chloroplast movement was observed directly under microscope across diverse land plant lineages, but differed in light dependence, ranging from light-independent to strictly or conditionally light-dependent response.

## Introduction

The intracellular environment is spatially and temporally heterogeneous. Chloroplasts move within plant cells and adopt specific arrangements in response to this heterogeneity to maintain efficient physiological activities, including photosynthesis (Stahl 1880; Zurzycki 1955; Suetsugu et al. 2017). The CO_2_ concentration experienced by chloroplasts is a major determinant of photosynthesis and has therefore long been thought to influence chloroplast movements and rearrangements (Haberlandt 1886; Senn 1908). In plants, intracellular heterogeneity of CO_2_ concentration arises from the combined effects of photosynthetic CO_2_ consumption in chloroplasts, respiratory and photorespiratory CO_2_ release in mitochondria, and exchange of CO_2_ across the plasma membrane (Evans et al. 1994; Tholen and Zhu 2011). Since CO_2_ diffuses approximately four orders of magnitude more slowly in water than in air, the distance from the gas-phase intercellular space is a major determinant of CO_2_ concentration at a given chloroplast position. Thus during the light period, when net photosynthesis occurs, CO_2_ concentration in the cortical cytoplasm is lower near cell surfaces in contact with the neighboring cells than near the cell surface exposed to the intercellular spaces (Terashima et al. 2006).

The chloroplast arrangement known as epistrophe has been described for a wide range of land plants since Frank (1872). Epistrophe refers to the localization of chloroplasts avoiding the cell surface in contact with neighboring cells and positioning along the cell surface exposed to the intercellular space. This arrangement is considered to facilitate CO_2_ acquisition by chloroplasts (Haberlandt 1886; Evans et al. 1994; Tholen et al. 2008) and has been suggested to potentially result from some form of chemotactic chloroplast movements in relation to CO_2_ (Haberlandt 1886; Senn 1908). However, direct experimental evidence for such CO_2_-induced chloroplast movements is scarce. In one cell-layered moss phyllids of *Funaria hygrometrica* and *Physcomitrium patens*, one-sided CO_2_ supply results in chloroplast accumulation toward the CO_2_ supplied side, a response termed CO_2_-tactic chloroplast movement (Senn 1908; Sugiyama and Terashima 2023). Other studies have reported that light-dependent chloroplast movements are modified by CO_2_. In filamentous cells of a green alga (*Mougeotia*), an abundant CO_2_ supply induces the high-light orientation, while CO_2_ depletion brings about the low-light orientation response (Mosebach 1958). In *Tradescantia albiflora* (Commelinaceae), the increase in leaf transmittance induced by high blue light in CO_2_-free gas was suppressed by CO_2_ supply, suggesting that CO_2_ inhibits the high light-avoidance response (Walczak and Gabryś 1981). In leaf mesophyll cells of a C_4_ plant (*Eleusine coracana*), lower CO_2_ concentrations induced greater aggregation responses of mesophyll chloroplasts toward bundle sheath cells in blue light (Kato et al. 2023). Collectively, these scattered observations suggest interactions between CO_2_ and light signaling in chloroplast movement, but the occurrence and characteristics of CO_2_-induced chloroplast movements across land plants remain largely unexplored.

We previously developed a double-chamber experiment system, enabling one-sided CO_2_ manipulation across *P. patens* phyllids, and demonstrated the CO_2_-tactic chloroplast movements (Sugiyama and Terashima 2023). However, whether CO_2_ and light signals interact remained unclear. Moreover, CO_2_-tactic chloroplast movement has not been reported outside the mosses (Bryophyta *sensu stricto*). Here, we report CO_2_-tactic chloroplast movements in one cell-layered photosynthetic tissues of *Marchantia polymorpha* (liverworts; Marchantiophyta) and *Adiantum capillus-veneris* (leptosporangiate ferns; Polypodiophyta). Furthermore, we compared the light dependence of CO_2_-induced chloroplast movements among these species, including *P. patens*. In our previous unpublished research project, we examined the effects of a bicarbonate gradient across leaf mesophyll protoplasts of *Arabidopsis thaliana* embedded in a transparent gellan-gum block. Chloroplasts tended to accumulate toward the higher bicarbonate concentration under red light with sensitivity to DCMU even in *phototropin* mutants (Ishida, Y. and Takagi, S. unpublished data). This observation motivated us to examine CO_2_-induced chloroplast movements in leaf mesophyll cells of a C_3_-photosynthetic angiosperm, and we investigated it in *Commelina benghalensis*. Although the effect of CO_2_ gradient was remained to be examined, we observed the chloroplast movements in response to the increases and decreases of CO_2_ concentration using time-lapse microscopy in isolated leaf mesophyll cells. Senn (1908) noted that, based on his observation in leaves of *Brassica oleracea*, the CO_2_ effect on chloroplast movement in complex photosynthetic tissues was hardly detected, and he even questioned the involvement of CO_2_ in the epistrophe arrangement. To address this historical question, we sought to determine how broadly CO_2_-induced chloroplast movements occur among land plants and how their dependence on light differs among lineages.

## Materials and methods

### Plant materials

The male accession of *Marchantia polymorpha*, ‘Takaragaike (Tak)-1,’ was asexually maintained (Ishizaki et al. 2008). Plants were cultured on a sheet of autoclaved filter paper (Cat. No. 1005-090, CYTIVA Whatman™) placed on half-strength Gamborg’s B5 medium (Gamborg’s B5 Medium Salt Mixture, Labology Co., Ltd. Japan) solidified with 0.8% agar at 18°C and 80% relative humidity in continuous white fluorescent light (FL40SEX-N-HG, NEC Lighting Ltd.) at a photon flux density (PFD) of 39–45 µmol m^-2^ s^-1^. PFD was measured with a quantum sensor for photosynthetically active radiation (400–700 nm, LI-250A, LI-COR). Thalli cultured for 4–6 weeks from gemmae were used for experiments. From the dorsal side of the thallial wing between the first and second dichotomous branching from the apical notch, the upper epidermis of the air chamber (also referred to as the air chamber roof) was dissected out (Suppl. Fig. S1a-1, S1b-1) and immersed in half-strength BCD + CaCl_2_ medium (Nishiyama et al. 2000). After overnight or three-day incubation at 18°C in the dark, epidermal strips were used for experiments. For the three-day dark incubation, epidermal strips were transferred to freshly prepared medium everyday under dim light to reduce microbial contamination. The interior–exterior polarity of the one cell-layered epidermis was identified from the air-pore morphology so as to orient the tissue during the experiments.

*Physcomitrium patens* (syn*. Physcomitrella patens*) Cove-NIBB strain (Nishiyama et al. 2000) was cultured on BCD medium. After 9–16 days of culture, several shoots emerged from each colony. Phyllids were collected and prepared as in Sugiyama and Terashima (2023) (see Suppl. Fig. S1a-2, S1b-2). The phyllids were immersed in half-strength BCD + CaCl_2_ medium and incubated in the dark overnight or for one week before experiments at 18°C. During the one-week dark incubation, the medium was replaced every two days under dim light. Since the one cell-layered phyllid was keeled adaxially along the midrib, the adaxial-abaxial polarity was discernible.

Prothalli of *Adiantum capillus-veneris* were prepared from spores collected in Hongo, Tokyo, in October 2021. Plants were cultured on half-strength Gamborg’s B5 0.8% agar medium. Prothalli were asexually propagated from fragmented prothalli every four weeks, and all plants used in this study originated from a single sporeling. Cultures were maintained at 23°C under continuous white fluorescent light at PFD of 50–70 µmol m^-2^ s^-1^. From 4–6 week-old cultures, heart-shaped prothalli without sporophytes were selected. The wing region around the notch was dissected (Suppl. Fig. S1a-3, S1b-3) and immersed in half-strength BCD + CaCl_2_ medium overnight at 23°C. Dorsiventral polarity was identified by the presence of rhizoids on the ventral side.

*Commelina benghalensis* was asexually propagated by cutting and grown in a mixture of vermiculite (Nittai, Osaka, Japan) and commercial culture soil (Metro-Mix 350, Sun Gro Horticulture, Bellevue, WA, USA) mixed at a 1:1 dry volume ratio, supplemented with solid fertilizer (200 mL per container; Co-op LP coat Mg-supplemented NPK 464 complex fertilizer neo, Co-op Chemical Co., Ltd. Japan). Plants were grown in containers (32×19 cm^2^, and 12 cm height) at a density of 4 plants per container (see Suppl. Fig. S11a). Each plant bore 5–10 shoots with about 5 leaves per shoot. Each container was watered every two days with 1 L of a 1/1000-strength nutrient solution (Hyponex 6-10-5, Hyponex Japan, Tokyo, Japan). The plants were cultured in a growth chamber (Bio Photo Chamber LX2100 NK system) under an 8-h light / 16-h dark cycle at 23°C and ca. 60% relative humidity, which did not induce flowering. White fluorescent light was used and PFD at plant height was ca. 300 µmol m^-2^ s^-1^. After watering in the light period, toward the end of the subsequent 14-h dark period, shoots with four fully expanded mature leaves were collected in dim light. Shoots were recut under water, placed on water-moistened paper towels (Kimtowel) in a plastic container in the dark, and used for experiments within 3 h after collection.

### Double-chamber system

One cell-layered plant tissues from *M. polymorpha*, *P. patens* and *A. capillus-veneris* were examined using the double-chamber system described in Sugiyama and Terashima (2023). The CO_2_ concentrations of the gases applied to the two opposite tissue surfaces were controlled independently (see also Suppl. Fig. S2a–c). The gas was humidified by passing through a 13 cm-long silicon tube filled with wet Kimwipes (S-200). The temperature inside the double chamber was maintained at 19-21°C. The plants were illuminated with blue (λ_max_ = 442 nm), red (λ_max_ = 625 nm), and/or far-red (λ_max_ = 730 nm) LEDs (10W High Power LED, LED Generic, Yamanashi, Japan) delivered via the four-branched optical fibers originally designed for a PAM fluorometer 101 system (Walz). Spectra of the light sources measured at the sample position in the chamber using a spectroradiometer (LA-105, Nippon Medical & Chemical Instruments) are shown in Suppl. Fig. S3. The PFD was measured with the quantum sensor. The entire experimental system was covered with black cloth to eliminate unintended external light.

### Quantification of chloroplast distribution in the double-chamber experiments

Quantification of chloroplast distribution for the double-chamber experiments was performed as described in Sugiyama and Terashima (2023). Chloroplast positions in *M. polymorpha*, *P. patens*, or *A. capillus-veneris* were classified into five categories relative to the observer’s line of sight under the microscope: *cis*, *anti*, *trans*, *cis’* and *trans’* (Fig. 1a and b). Chloroplasts on the upper periclinal wall facing the observer (exterior, adaxial, or dorsal surfaces) were categorized as *cis*, those on the anticlinal walls were categorized as *anti*, whereas those on the opposite, lower periclinal wall (interior, abaxial, or ventral surfaces) were categorized as *trans*. Intermediate positions where chloroplast are in contact with the junctions of periclinal and anticlinal walls were categorized as *cis’* (between *cis* and *anti*) and *trans’* (between *trans* and *anti*). Cells adjacent to air-pore cells and/or assimilatory filaments in *M. polymorpha*, as well as cells adjacent to the midrib in *P. patens*, and cells bearing a rhizoid in *P. patens* phyllids and in *A. capillus-veneris* thalli were excluded from quantification. Plants were observed under light microscope (BX50 equipped with DP71, Olympus) immediately (< 15 min) after experimental treatments. Chloroplast fractions in each positional category were calculated as:

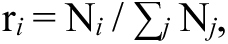

**Fig. 1.**
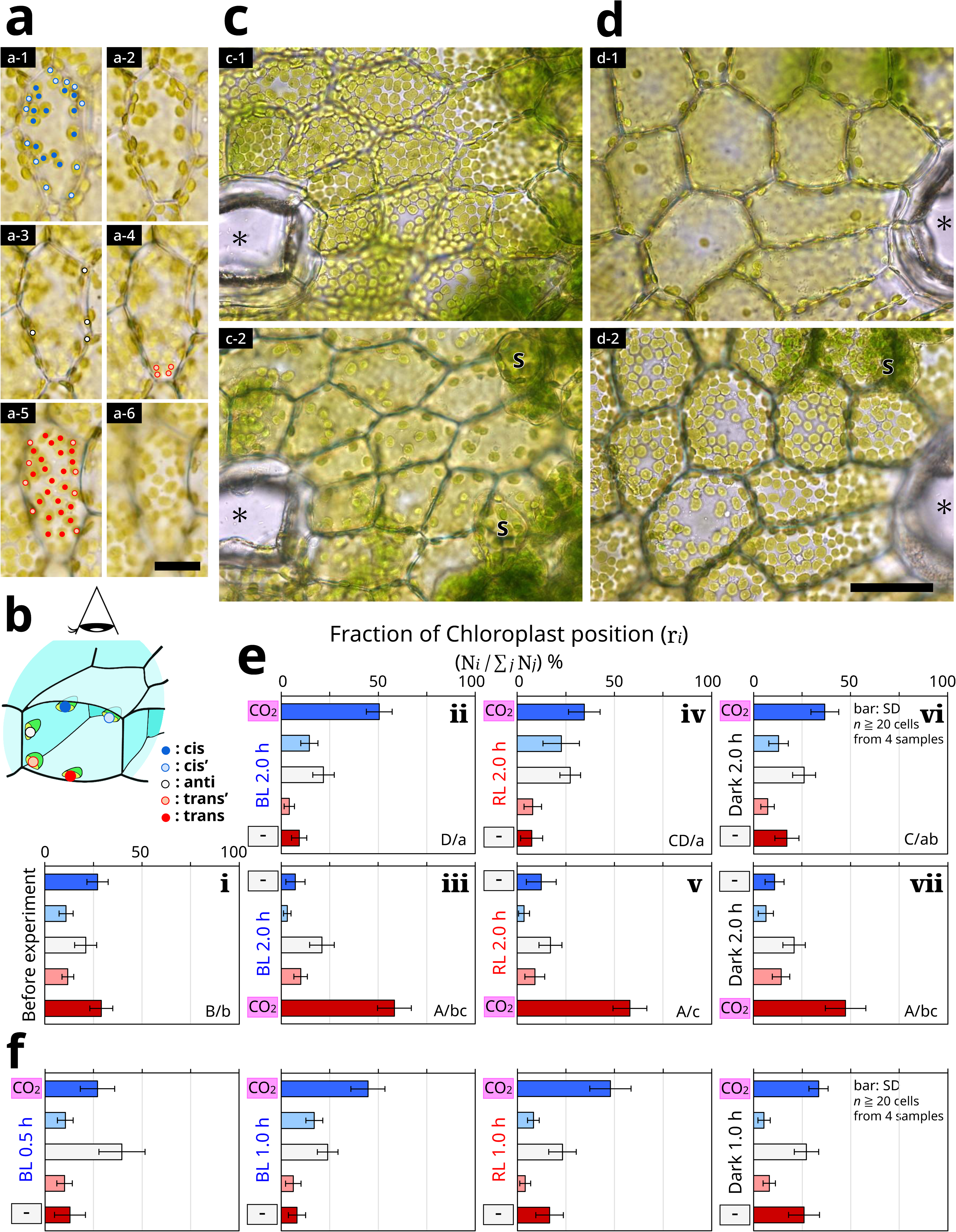
CO_2_-tactic chloroplast movements in *M. polymorpha* epidermis under different light qualities. CO_2_-tactic chloroplast movements in *M. polymorpha*. CO_2_ concentrations were 0 ppm (indicated as “-”) and 700 ppm (indicated as “CO_2_”), and O_2_ was 21%. Epidermal strips were illuminated with blue (BL) or red light (RL) at 40 µmol m⁻² s⁻¹ (20 µmol m⁻² s⁻¹ from each side) or kept in darkness (Dark) (0 µmol m^-2^ s^-1^ in PFD). **(a)** Representative focal series used for quantification of chloroplast positions in an overnight dark-incubated air-chamber roof of *M. polymorpha* from the *cis* (exterior) side (**a-1**) to the *trans* (interior) side (**a-6**). Under blue light illumination, 0 ppm CO_2_ was supplied to the *cis* side and 700 ppm to the *trans* side. Scale bar = 20 μm. **(b)** Chloroplast positions were categorized as *cis* (blue filled circles; also shown in **a-1**), *cis’* (blue open circles; **a-1**), *anti* (open circles; **a-3**), *trans’* (red open circles; **a-4**, **a-5**), and *trans* (red filled circles; **a-5**) according to their positions relative to the observer (eye icon). **(c)** and **(d)** Representative pairs of exterior (**c-1**and **d-1**) and interior (**c-2** and **d-2**) surfaces of epidermis. Gas containing 700 ppm CO_2_ was supplied to the exterior (**c**) or interior (**d**) side, whereas the gas containing 0 ppm CO_2_ was to the interior (**c**) or exterior (**d**) side for 2 h blue light irradiation. Three day dark-incubated plants were used. Air pores and assimilatory filaments are indicated by asterisks and S, respectively. Scale bar = 50 μm. **(e)** Fractions of the number of chloroplasts in each category to the total number of chloroplasts (r*_i_* = N*_i_* / ∑*_j_* N*_j_*, where *i* denotes *cis*, *cis’*, *anti*, *trans’* or *trans*, and the summation is taken over all five categories) before (**e-i**) and after (**e-ii** to **vii**) the double chamber experiment for 2.0 h are shown. Bars indicate means ± SD. Three day dark-incubated plants were used. Kruskal-Wallis tests showed *P* < 0.001 for both indices *e* and *f*. Uppercase (for *e*) and lowercase (for *f*) letters shown at right bottom of each panel (*e*/*f*) indicate significant differences according to Dwass-Steel-Critchlow-Fligner (DSCF) pairwise comparison (*P* < 0.01); groups sharing no letter differ significantly. This corresponds to *P* < 0.02, if Bonferroni correction for the concurrent analyses of *e* and *f* is adopted. Letters were assigned in ascending order of mean values of each index. **(f)** Chloroplast arrangements after 0.5 and 1.0 h experimental treatments are shown using positional fractions of chloroplasts (r*_i_*). The CO_2_ concentrations were 700 ppm | 0 ppm (exterior | interior). Plants were three day dark incubated prior to experiments.

where *i* denotes *cis*, *cis’*, *anti*, *trans’* or *trans*, and the summation is taken over all five categories. The fractions thus obtained are shown in Figs. 1–5. Histograms of the total chloroplast number per cell are shown in Suppl. Fig. S4.

**Fig. 2.**
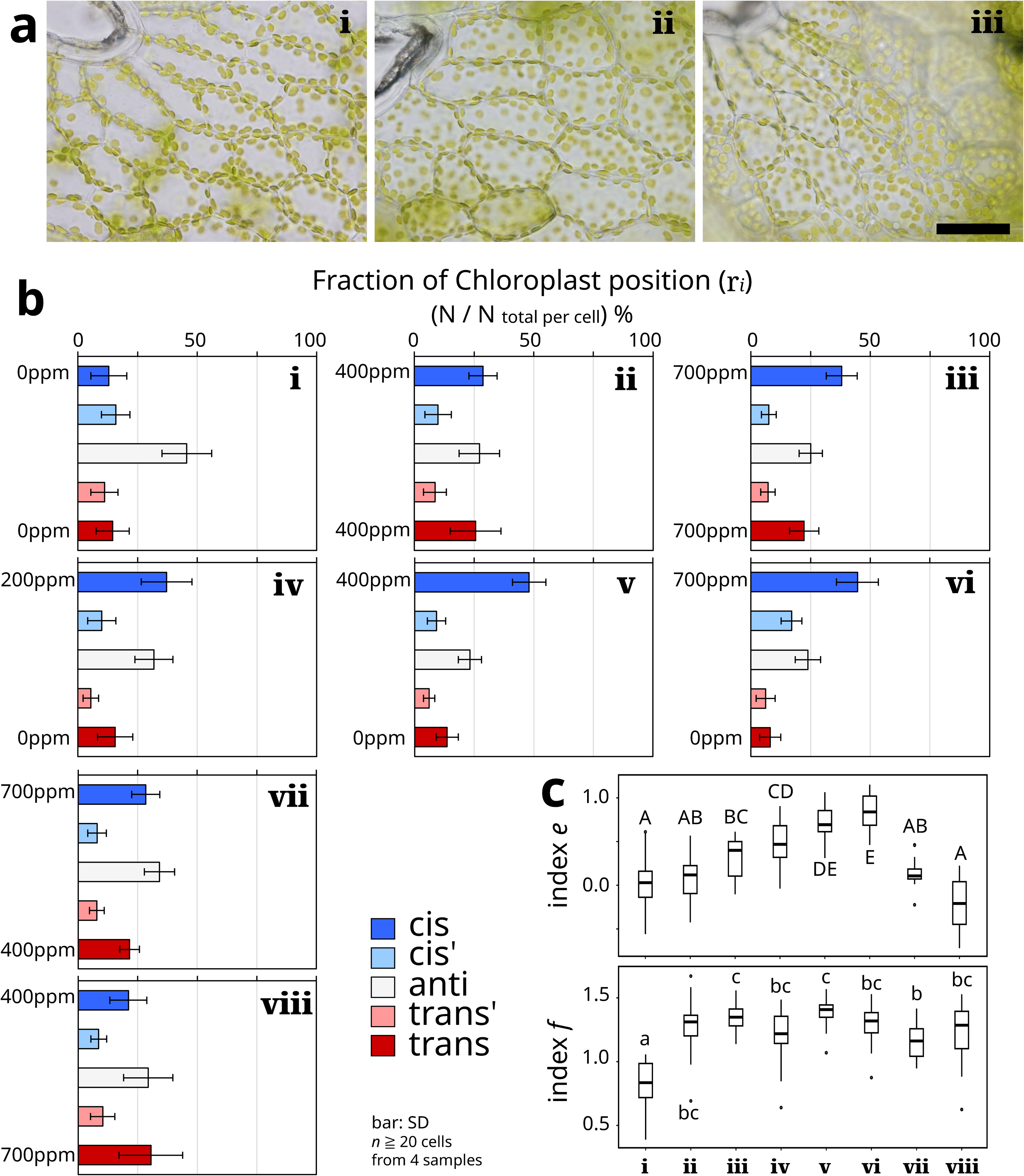
CO_2_-concentration dependence of chloroplast movements in *M. polymorpha*. CO_2_ dependence of chloroplast movements in *M. polymorpha*. Epidermal strips were exposed to the indicated CO_2_ concentrations for 2.0 h under blue light at 40 µmol m⁻² s⁻¹ (20 µmol m⁻² s⁻¹ from each side). O_2_ was 21%. Three day dark-incubated plants were used. **(a)** Representative photographs of exterior surfaces of the air-chamber epidermis. Scale bar = 50 µm. **(b)** Chloroplast arrangements after 2-h double-chamber experiments are shown using positional fractions (r*_i_*) as in Fig. 1. The CO_2_ concentrations were as indicated in the panels. **(c)** Indices *e* and *f* are shown as box plots. Differences in *e* and *f* were both statistically significant (*P* < 0.001, Kruskal-Wallis test). groups sharing no letter differ significantly (*P* < 0.01, DSCF). The same Roman numerals in the photographs (**a**), the bar graphs (**b**), and below the box plots (**c**) indicate the corresponding experimental conditions.

**Fig. 3.**
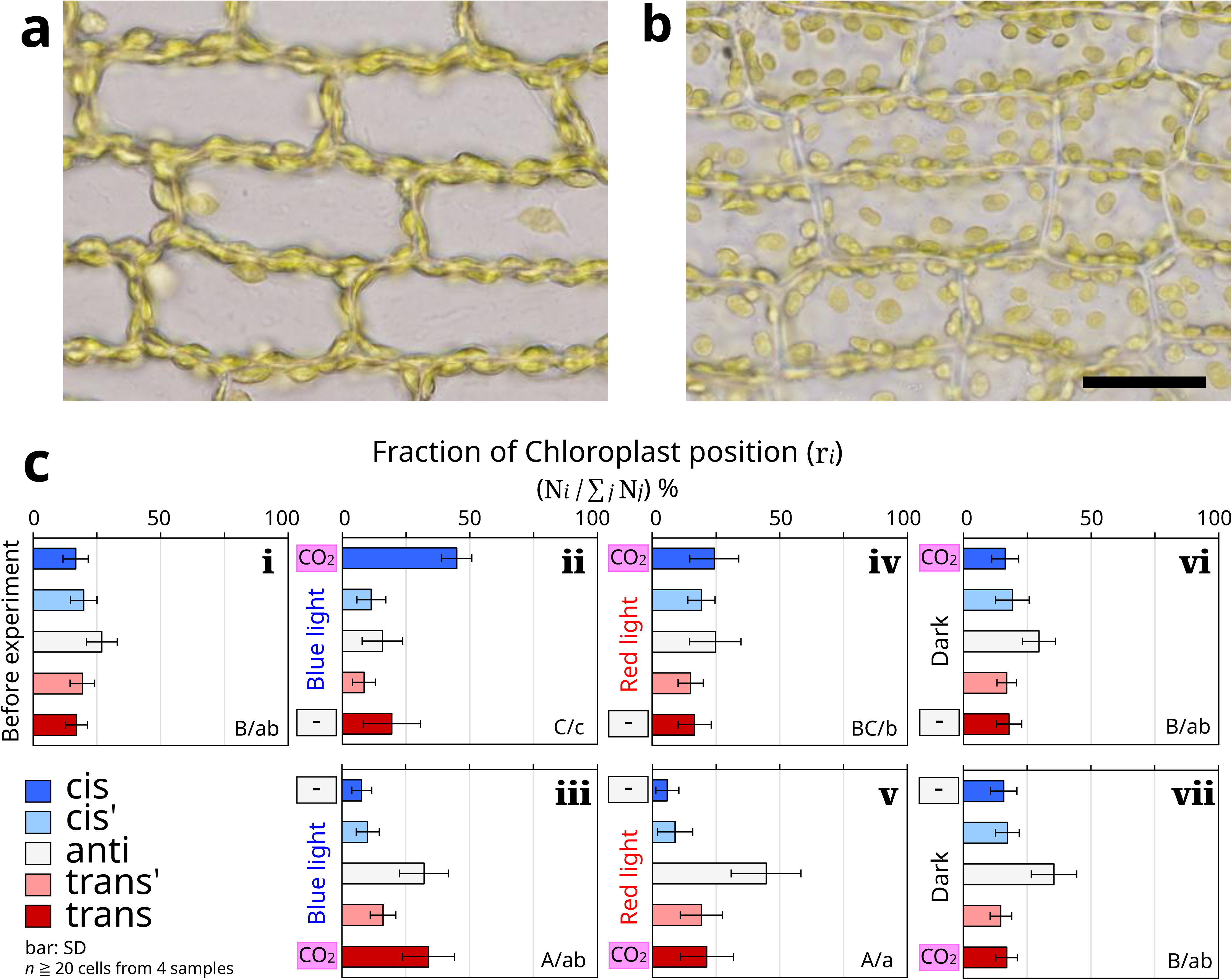
CO_2_-tactic chloroplast movements in *P. patens* phyllids after one-week dark treatment. Representative photographs of the adaxial surface of *P. patens* phyllids after the overnight **(a)** and one-week **(b)** dark treatment. Scale bar = 50 μm. **(c)** Chloroplasts arrangements before (**c-i**) and after (**c-ii** to **c-vii**) the double-chamber experiment for 2.0 h in phyllids dark incubated for one-week. CO_2_ concentrations were 0 ppm (indicated as-) | 700 ppm (indicated as CO_2_), O_2_ concentration was 21%, and the PFD levels were 0 µmol m^-2^ s^-1^ (Dark), or 40 µmol m^-2^ s^-1^ (20 µmol m^-2^ s^-1^ from each side) for both BL and RL. Differences in indices *e* and *f* were both statistically significant (*P* < 0.001, Kruskal-Wallis test); groups sharing no letter differ significantly (*P* < 0.01, DSCF) as in Fig. 1.

**Fig. 4.**
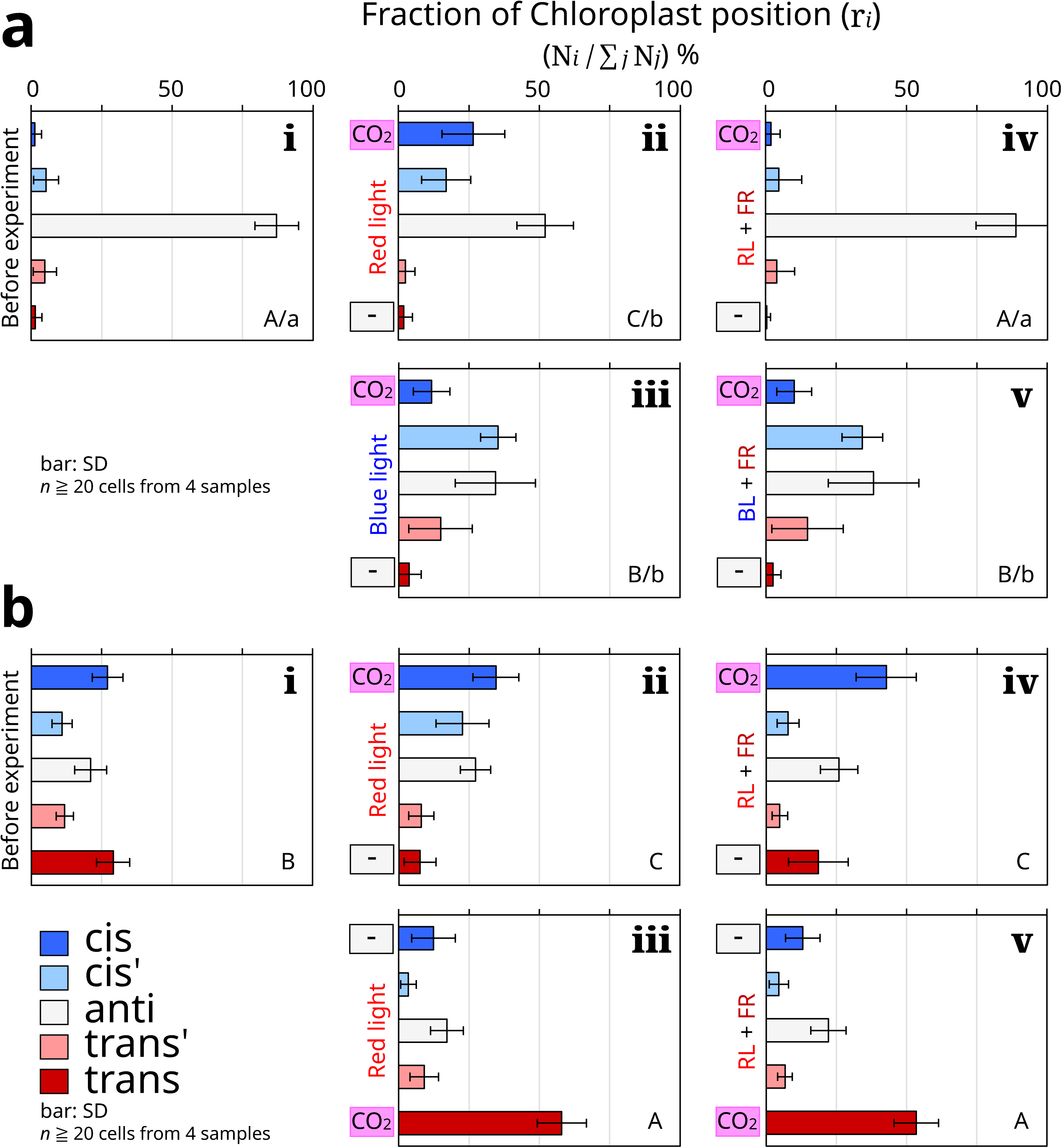
Effects of FR light on CO_2_-tactic chloroplast movements in *P. patens* and *M. polymorpha*. Chloroplast arrangements before and after 2-h double chamber experiment are shown. In both (**a**) and (**b**) experiments, CO_2_ concentrations were 0 ppm (indicated as-) | 700 ppm (indicated as CO_2_), and O_2_ was 21%. **(a)** The phyllids of *P. patens* were illuminated with RL at 30 µmol m^-2^ s^-1^ (15 µmol m^-2^ s^-1^ from each side) or BL at 50 µmol m^-2^ s^-1^ (25 µmol m^-2^ s^-1^ from each side). When present, FR was at 60 µmol m^-2^ s^-1^ (30 µmol m^-2^ s^-1^ from each side) or at 100 µmol m^-2^ s^-1^ (50 µmol m^-2^ s^-1^ from each side) for the RL or BL experiments. Overnight dark-incubated plants were used. **(b)** Epidermal strips of *M. polymorpha* were illuminated with RL at 40 µmol m^-2^ s^-1^ (20 µmol m^-2^ s^-1^ from each side). When present, FR was 80 µmol m^-2^ s^-1^ (40 µmol m^-2^ s^-1^ from each side). Three day dark-incubated plants were used. Differences in indices *e* and *f* were both statistically significant (*P* < 0.001, Kruskal-Wallis test); groups sharing no letter differ significantly (*P* < 0.01, DSCF) as in Fig. 1.

**Fig. 5.**
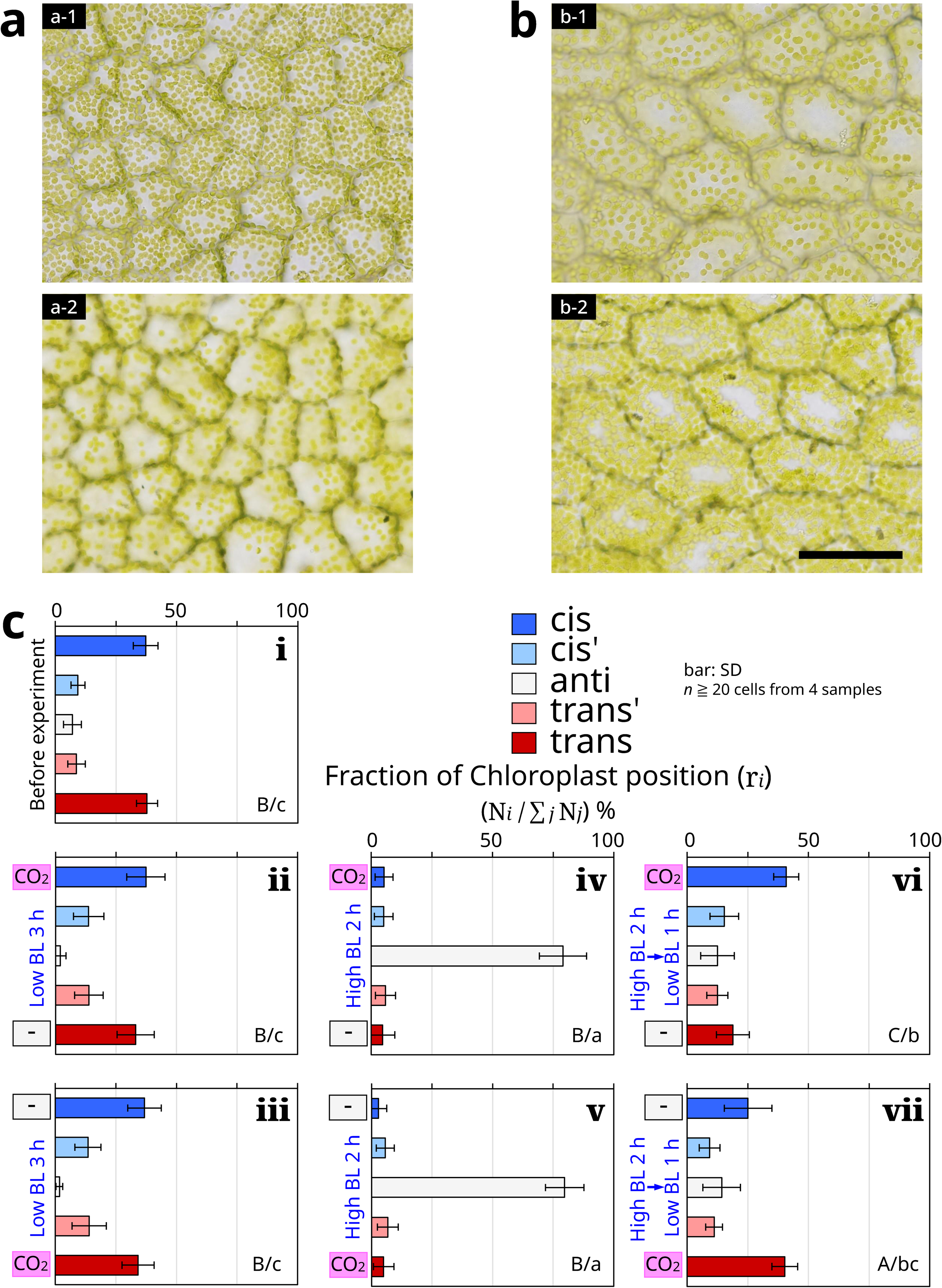
CO_2_-tactic chloroplast movements in prothalli of *A. capillus-veneris*. Chloroplast movements in prothalli of *A. capillus-veneris* under different blue-light treatments. During experiments, CO_2_ concentrations were 0 ppm (indicated as -) | 700 ppm (indicated as CO_2_), and O_2_ was 21%. **(a)** and **(b)** Representative focal pairs of dorsal (**a-1**and **b-1**) and ventral (**a-2** and **b-2**) surfaces of prothalli. The gas containing 700 ppm CO_2_ was supplied to the dorsal (**a**) or ventral (**b**) side and 0 ppm CO_2_ was to the opposite side for 2.0 h at 150 µmol m^-2^ s^-1^ BL (75 µmol m^-2^ s^-1^ each side) (High BL) and subsequently at 10 µmol m^-2^ s^-1^ irradiation (5 µmol m^-2^ s^-1^ each side) (Low BL) for 1.0 h. Scale bar = 100 μm. **(c)** Chloroplast arrangements represented by positional fractions of chloroplasts before (**c-i**) and after (**c-ii** to **vii**) the double-chamber experiments. The prothalli were illuminated with low BL, high BL, or high BL and subsequently low BL as indicated in each panel. Differences in indices *e* and *f* were both statistically significant (*P* < 0.001, Kruskal-Wallis test); groups sharing no letter differ significantly (*P* < 0.01, DSCF) as in Fig. 1.

### Statistical analyses for double-chamber experiments

The one-sidedness index *e* (*e* = 2 r*_cis_* + r*_cis’_* – r*_trans’_* – 2 r*_trans_*) and the flatness index *f* (*f* = 2 r*_cis_* + r*_cis’_* + r*_trans’_* + 2 r*_trans_*) were calculated as described in Sugiyama and Terashima (2023). The Kruskal-Wallis test and the *post-hoc* pairwise comparison by the Dwass-Steel-Critchlow-Fligner (DSCF) multiple comparison method were employed to evaluate differences in these indices among treatments. Uppercase and lowercase letters indicate significant differences in indices *e* and *f*, respectively, assigned in ascending order of mean values of each index within each figure. Statistical analyses were performed on JAMOVI (Version 2.3, The jamovi project 2022).

### Isolation of leaf mesophyll cells of *C. benghalensis*

A silicone rubber tube (7 mm high, 9 mm inner diameter) was filled with 0.8% (w/v) gellan gum gel containing 10 mM MES-BTP (2-Morpholinoethanesulphonic acid; Bis-Tris Propane) at pH 6.5, 30 mM KCl and 1 μM CaCl_2_. The youngest mature leaf was collected from a *C. benghalensis* shoot and the adaxial epidermis of the leaf was peeled off using tweezers (see Suppl. Figs. S11b and S12a-1). The exposed mesophyll was gently scraped using the slightly curved edge of tweezers (Suppl. Fig. S12a-2) and the adaxial palisade mesophyll cells were collected. The collected cells were mounted on top surface of the gellan gum gel with 10 μL of the buffer solution containing 10 mM MES-BTP (pH 6.5), 30 mM KCl and 1 μM CaCl_2_, and were spread over the surface of the gel to form a one-cell layer (Suppl. Fig. S12a-3, -4 and -5). Cells were washed at least twice by adding 10 μL of the buffer from one side of the gel-top surface and removing it from the opposite side of the gel top with Kimwipes. Older mature leaves were unsuitable because their mesophyll cells were tightly attached to each other and could not be isolated.

### Microscopic time-lapse observations of isolated mesophyll cells on the gel surface in the single-chamber system

A custom-made brass single chamber with top and bottom glass windows, with internal dimensions measuring 20 ×20 mm^2^ and 10 mm in height was used. Cells prepared on the gellan gum gel placed in the single chamber were kept in the dark for at least 30 min. The gel was in contact with the bottom window, allowing the cells to be illuminated from below and observed from above. Tween^TM^ 20 was applied to the inner surface of the top window as an anti-fogging agent. By circulating temperature-controlled water using a water bath (Cool circulator, CB-15, AS ONE, Osaka, Japan) through a water channel in the brass walls, the chamber temperature was maintained at 23°C.

The chamber was mounted on an upright microscope (BX50, Olympus) equipped with a long working-distance objective and a CCD camera (SLMPM x20 and DP71, Olympus). A halogen lamp, the light source of the microscope, was used for white-light illumination. For red-light illumination, a long-pass filter with a cut-off wavelength of 600 nm (Stage-series, AMZ System Science, Osaka, Japan) was inserted in the light path (Suppl. Fig. S12c). Spectra of light sources transmitted through the gellan gum gel at the position of the isolated cells in the chamber were measured with the spectroradiometer (Suppl. Fig. S12d). The PFD level at the isolated cells was adjusted with the field diaphragm of the microscope. A sheet of tracing paper was placed on the bottom window of the chamber as an optical diffuser (Suppl. Fig. S12c). PFD was measured using the quantum sensor.

Humidified gas mixture was prepared and introduced into the single chamber at a flow rate of 80 mL min^-1^. The bottom surfaces of the cells were adhered to the gel and the top surfaces of the cells were exposed to the gas mixture. Cells were illuminated from their bottom surfaces during observation (Suppl. Fig. S12b-2). In this configuration, irradiance was expected to be greater near the upper and lower cell surfaces than along the lateral surface; the term “lateral” used in this paper does not refer to its conventional meaning in plant anatomy (Suppl. Fig. S12b-2). Accordingly, chloroplasts visible near the center of the cells corresponded primarily to those along the upper cell surface (observer-facing position), whereas peripheral chloroplasts corresponded mainly to those taking lateral positions (Suppl. Fig. S12b-1). The observer-facing position is geometrically analogous to the face position associated with the accumulation response in chloroplast photorelocation. This position also corresponds to the cell surface directly exposed to the CO_2_-controlled gas mixture in the single-chamber system.

### Image processing and quantification of chloroplast distribution in the single-chamber observations

The time-lapse changes in chloroplast distribution in the isolated palisade mesophyll cells were evaluated using two indices: the coverage index *c* and the distance index *d*. Index *c* represents the fraction of a two-dimensional projection area of frontal cell surface covered by chloroplasts relative to the whole cell, and index *d* represents the average normalized distance of chloroplast-covered area from the cell boundary in the projection. These indices were obtained using Fiji (Schindelin et al. 2012) as follows (Fig. 6). The boundary of the two-dimensional projection of a cell and boundaries of chloroplasts on the frontal surface of the cell (*e.g.*, Fig. 6a _time1_ and a _time2_) were manually traced (b _cell boundary_ and b _time1_). These traces were filled and binarized with Fiji (c _cell boundary_, c _time1_ and c _time2_), and the cell projection area (*A*_cell_) and the projection area of chloroplasts on the frontal cell surface (*A*_chl_) were obtained. The binarized cell-boundary projection (c _cell boundary_) was converted into a distance map expressed by grey values ranging from 0 (cell boundary, black) to 255 (the most distant point in the projected area from cell boundary, white) using Fiji (d _cell boundary_). The binarized chloroplast projections (c _time1_ and c _time2_) were overlaid onto the distance map of cell boundary (d _cell boundary_) and converted into minimum grey-value images (d _time1_ and d _time2_). These images encode the distance of each chloroplast-covered pixel from the cell boundary. By dividing by 255, the grey value assigned to each pixel was linearly normalized to range between 0 and 1 (*D*). The *D* values of all pixels were summed (*D*_sum_) for both the entire cell area (*D*_sum,cell_) and the chloroplast-covered area (*D*_sum,chl_). Finally, to evaluate the chloroplast positionings in *C. benghalensis* mesophyll cells, the coverage index *c* and the distance index *d* were calculated as: *c* = *A*_chl_ / *A*_cell_, and *d* = *D*_sum,chl_ / *A*_chl_ (Fig. 6c and d).

**Fig. 6.**
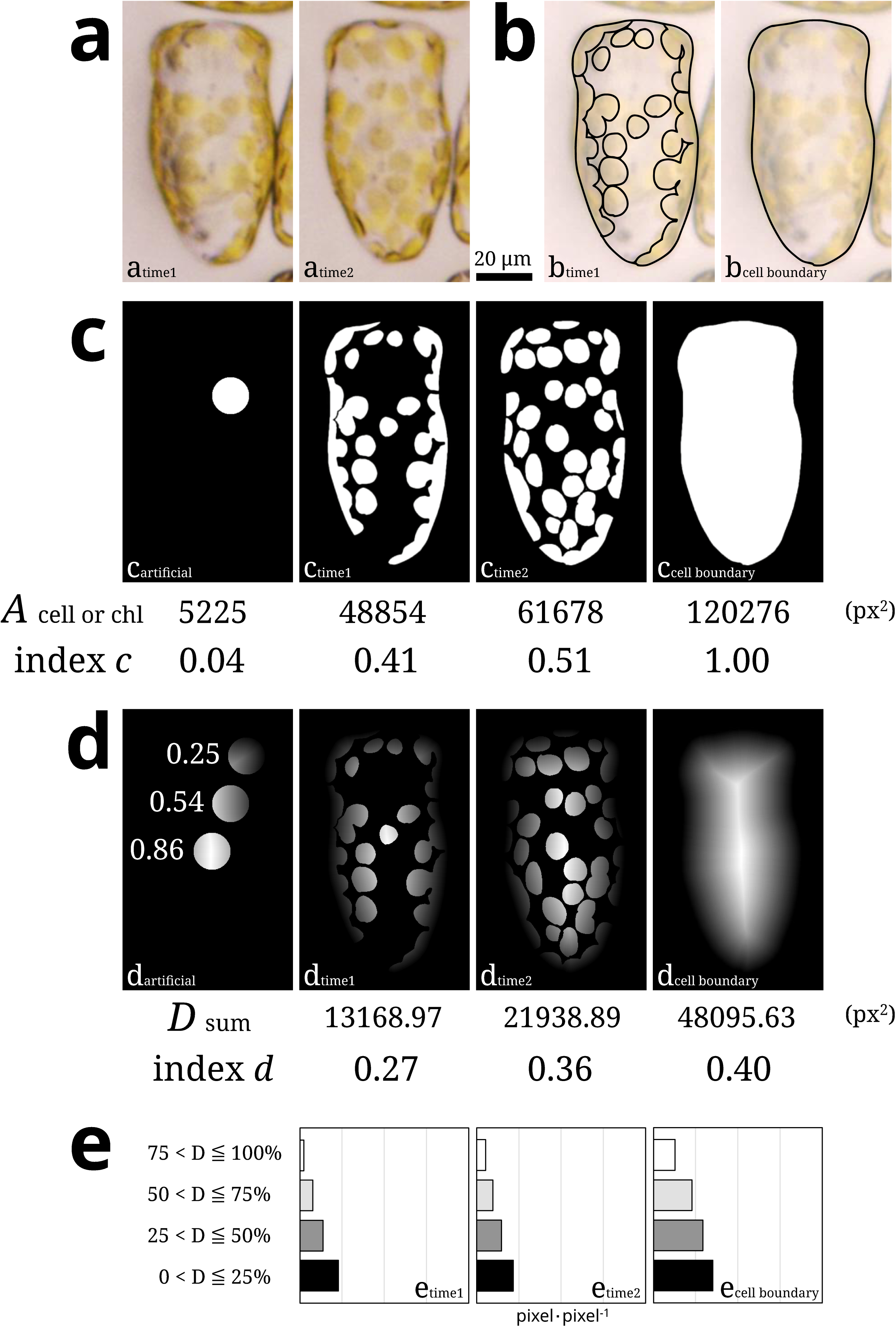
Quantification of chloroplast arrangements in isolated cells of *C. benghalensis*. Workflow for calculating the coverage index (*c*) and distance index (*d*). Representative images are shown at successive stages of image processing: **(a)** original micrographs, **(b)** manual tracings, **(c)** binarized images, **(d)** distance maps, and **(e)** histograms of pixel numbers binned according to the normalized distance value (*D*). The cell boundary projection (**b _cell boundary_**) and chloroplast projections (**b _time1_**) were manually traced from the original images (**a**). These tracings were converted into binarized images (**c _cell boundary_**, **c _time1_**, and **c _time2_**). The hypothetical chloroplast arrangement (**c _artificial_**) was generated to illustrate the behaviour of the indices. The distance map of the cell boundary (**d _cell boundary_**) was overlaid with the chloroplast projections to generate distance maps of chloroplast-covered regions (**d _time1_**, **d _time2_**, and **d _artificial_**). Values shown below each panel indicate the projected area (*A*, px²), the sum of normalized distance values (*D*_sum_), the coverage index (*c*), or the distance index (*d*) calculated from the corresponding image. Values beside the circular traces in **d _artificial_** indicate the corresponding distance index (*d*). Scale bar = 20 μm. Original images measured 376 × 620 pixels.

The coverage index *c* ranges from 0 to 1. If the entire cell surface is covered with chloroplasts, then *c* = 1 (Fig. 6c _cell boundary_); if no chloroplasts are present on the frontal surface, then *c* = 0. The distance index *d* approaches 1 when chloroplasts are concentrated near the center of the cell projection and approaches 0 when they are concentrated near the cell periphery (Fig. 6d _artificial_). Values of *d* were not calculated when no chloroplasts were present on the frontal surface. Both indices increase during accumulation responses and decrease during avoidance responses. Separate histograms of pixel counts were generated for the entire cell area and for the chloroplast-covered area by binning pixels according to their *D* values. The indices *c* and *d*, and corresponding histograms of *D* calculated as above are shown in Figs. 7–9.

**Fig. 7.**
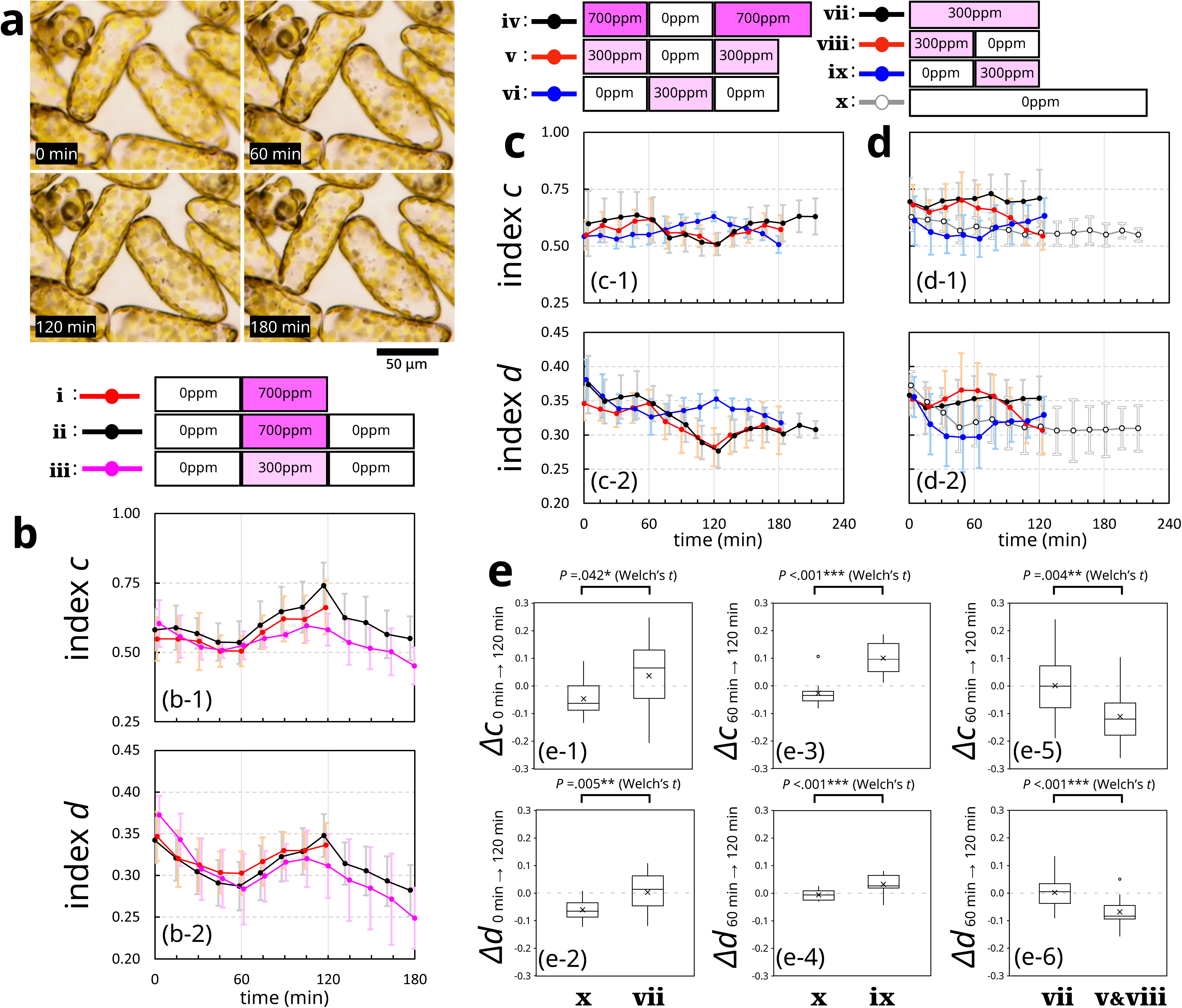
CO_2_-induced chloroplast movements in *C. benghalensis*. CO_2_-induced chloroplast movements in isolated mesophyll cells of *C. benghalensis* observed in the single-chamber system. O_2_ was 21%, and CO_2_ concentrations were changed as indicated in the panels. **(a)** Representative time-lapse images of an isolated mesophyll cell used to calculate the indices shown in treatment **ii** of panel (**b**). Images were acquired at 0, 60, 120, and 180 min. Scale bar = 50 μm. **(b–d)** Temporal changes in indices *c* (**b-1**, **c-1**, **d-1**) and *d* (**b-2**, **c-2**, **d-2**) measured at 15-min intervals under white light at 64 μmol m⁻² s⁻¹ (**b**) or 153 μmol m⁻² s⁻¹ (**c**, **d**). CO_2_ concentrations were changed as indicated in the panels. Data points represent means ± SD. Sample sizes were as follows: (**i**) *n* = 15 cells (3 samples); (**ii**) 21 (3); (**iii**) 5 (1); (**iv**) 5 (1); (**v**) 15 (3); (**vi**) 5 (1); (**vii**) 15 (3); (**viii**) 5 (1); (**ix**) 20 (3), and (**x**) 11 (2). **(e)** Box plots showing temporal changes in indices between the indicated treatments. Welch’s *t*-test was used for statistical comparisons. Exact *p* values are shown in the panels, and significance levels are indicated by asterisks. For statistical analysis, data from treatments **v** and **viii** were combined (**v & viii**; *n* = 20 cells from 4 samples).

**Fig. 8.**
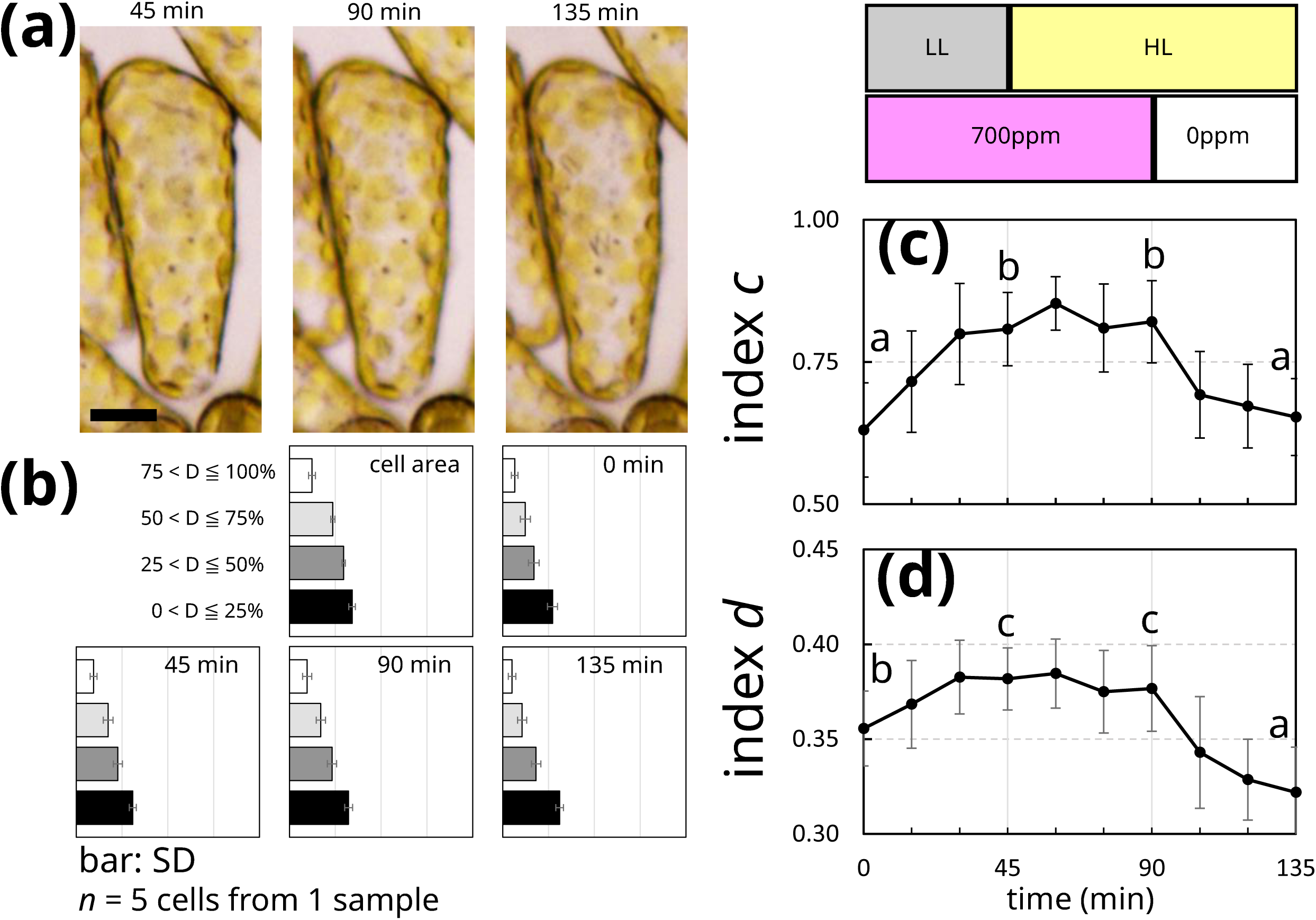
High light-avoidance response inhibited by high-CO_2_ in *C. benghalensis*. Chloroplast movements during sequential changes in light intensity and CO_2_ concentration. O_2_ was 21%. **(a)** Representative time-lapse images obtained using the single-chamber system. Time point of each panel is indicated at the top. Scale bar = 20 μm. **(b)** Histograms of pixel numbers binned by *D* levels in each time-lapse slice. **(c)** and **(d)** Temporal changes of indices *c* and *d*, calculated from the same time-lapse series. Data points represent means ± SD. CO_2_ concentrations and light levels were changed as indicated in the panels. White light at 5.0 µmol m^-2^ s^-1^ (LL) was followed by HL at 153 µmol m^-2^ s^-1^. Differences in indices *c* and *d* (t = 0, 45, 90 and 135 min) were both statistically significant (*P* < 0.001, one-way repeated-measures ANOVA. *F*(3,48) = 66.9, *η*^2^_G_ = 0.606 for index *c* and *F*(3,48) = 54.2, *η*^2^_G_ = 0.576 for index *d*.); groups sharing no letter differ significantly (*P* < 0.01, *post-hoc* pairwise *t*-test, Tukey HSD).

**Fig. 9.**
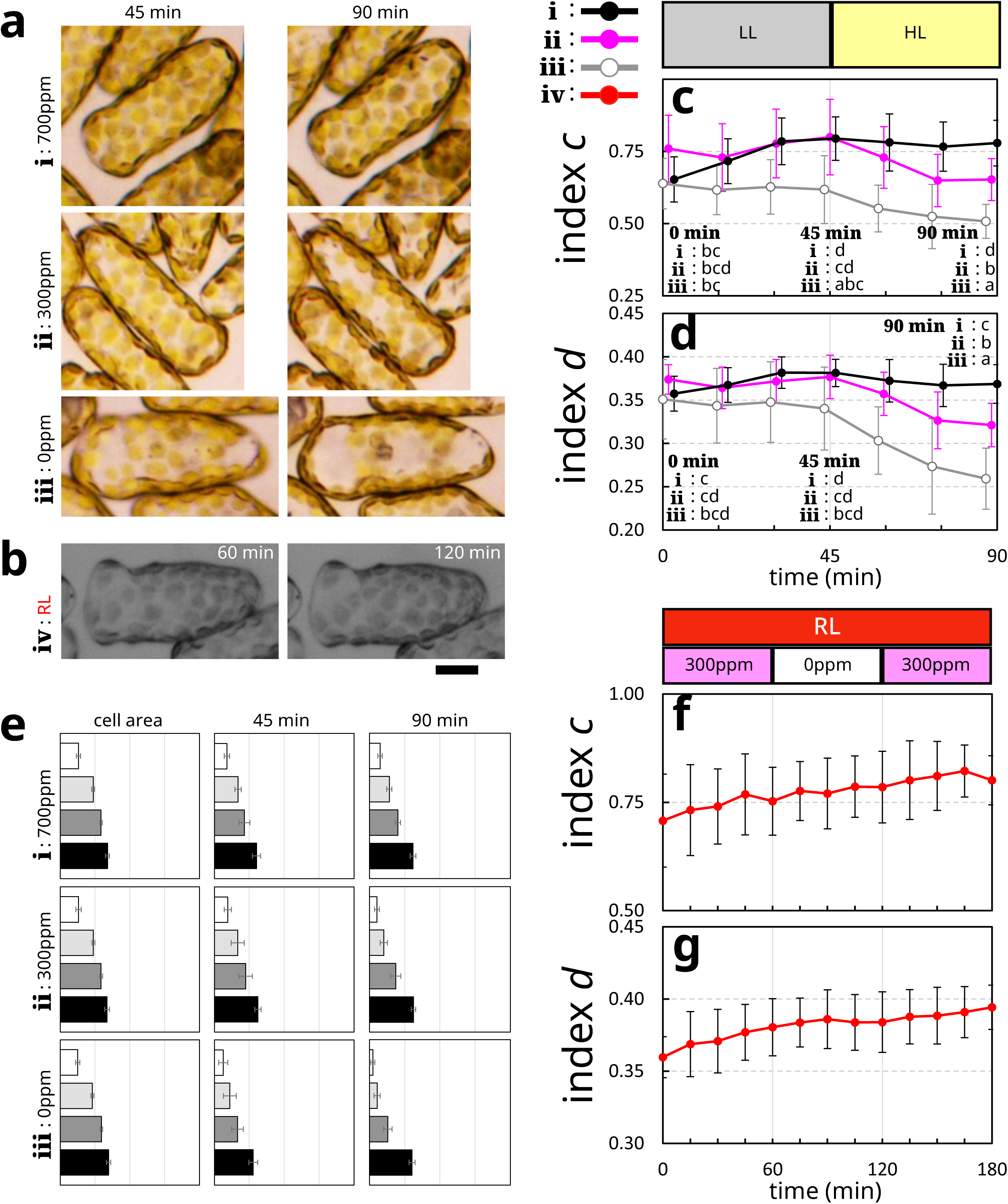
CO_2_ effect on photorelocations in *C. benghalensis*. Chloroplast photorelocation under the indicated CO_2_ concentrations. O_2_ was 21%. **(a)** and **(b)** Representative time-lapse images in the single-chamber system. CO_2_ concentrations (**a**) and light colors (**b**) are indicated on the left of each panel. Scale bar = 20 μm. **(c), (d), (f)** and **(g)** Temporal changes of indices *c* (**c** and **f**) and *d* (**d** and **g**) calculated from the same time-lapse observations (**a** and **b**). Data points represent means ± SD. CO_2_ concentration was continuously 700 (**i**), 300 (**ii**) or 0 (**iii**) ppm or changed as shown in the panel (**iv**). White light at 5 µmol m⁻² s⁻¹ (LL) was followed by high light at 153 µmol m⁻² s⁻¹ (HL) (**i**, **ii**, and **iii**) or red light at 155 µmol m^-2^ s^-1^ was illuminated (**iv**). **(e)** Histograms of pixel numbers binned according to *D* values for each time-lapse slice. The effects of CO_2_ concentration, time (0, 45, and 90 min), and their interaction on indices *c* and *d* were all statistically significant (*P* < 0.001, Brunner-type nonparametric longitudinal factorial analysis; for index *c*, *ATS*(df = 1.51) = 17.86 for CO_2_, *ATS*(1.96) = 24.14 for time, and *ATS*(3.45) = 19.01 for the CO_2_ × time interaction; for index *d*, *ATS*(1.69) = 10.24 for CO_2_, *ATS*(1.97) = 58.28 for time, and *ATS*(3.02) = 15.22 for the CO_2_ × time interaction); groups sharing no letter differ significantly (*P* < 0.05, *post-hoc* multiple-contrast test). (**i**) *n* = 13 cells (3 samples); (**ii**) 11 (2); (**iii**) 15 (3); and (**iv**) 12 (3).

### Statistical analyses for single-chamber observations

For statistical analyses, indices *c* and *d*, as well as their time-dependent differences, *Δc* _t1_ *→* _t2_ = *c*(t_2_) – *c*(t_1_), and *Δd* _t1_ *→* _t2_ = *d*(t_2_) – *d*(t_1_), were evaluated. For comparisons between two groups in Fig. 7, Welch’s *t*-test was adopted. For consecutive measurements within the same time-lapse in Fig. 8, repeated-measures ANOVA followed by *post-hoc* pairwise *t*-tests was used. These analyses were conducted using JAMOVI (Version 2.3).

For Fig. 9, indices *c* and *d* were analyzed using the Brunner-type nonparametric longitudinal factorial analysis (Brunner et al. 2002). CO_2_ concentration was treated as the between-subject factor and time as the repeated-measures factor. Hypotheses were formulated in terms of unweighted relative marginal effects (H_0_^p^; Konietschke et al. 2010). Main and interaction effects were tested using the ANOVA-type statistic (ATS), and pairwise contrasts among the nine CO_2_ × time combinations were evaluated using a multiple-contrast test with the Fisher-type approximation (Brunner et al. 2002). Analyses were performed using nparLD (Version 2.3.1, Noguchi et al. 2012) in R (Version 4.6.1, R Core Team 2026). Significant differences in indices *c* and *d* identified by the multiple-contrast test are represented by letter combinations. Groups sharing no letter differ significantly.

## Results

### CO_2_-induced chloroplast movements in the epidermis of *M. polymorpha* in the double chamber

In one cell-layered epidermal strips of *M. polymorpha* incubated overnight in the dark, one-sided CO_2_ supply for 2 h induced chloroplasts to take periclinal (either *cis* or *trans*) positions on the CO_2_ supplied side not only in blue or red light, but also in the dark (Suppl. Fig. S5 and S6). Next, we expected that sufficient dark treatment would be useful to eliminate the effects of preceding illumination. A three-day dark incubation was expected to be enough to induce an anticlinal dark rearrangement based on a previous report using the same species (Komatsu et al. 2014). However, we found that after such a treatment, chloroplasts were distributed approximately evenly between anticlinal and periclinal positions (Fig. 1e-i). Epidermal samples subjected to this three-day dark incubation showed more pronounced CO_2_-tactic rearrangements than those kept in the dark overnight (Fig. 1 and Suppl. Fig. S5, S6 and S7). In red light and in the dark, chloroplast migrations away from the 0 ppm-CO_2_ side were slower than those in blue light (Fig. 1e).

When the CO_2_ concentrations in the two half-chambers were equal, chloroplasts were evenly distributed between the exterior and interior periclinal positions of the epidermis, and number of chloroplasts in periclinal positions increased with increasing CO_2_ concentration (Fig. 2a, b, and c-i,-ii,-iii). When the CO_2_ concentrations of the two half-chambers were set at 700 ppm | 0 ppm, 400 ppm | 0 ppm, or 200 ppm | 0 ppm (exterior side | interior side), chloroplasts moved toward the CO_2_-supplied exterior side (Fig. 2b-iv,-v and-vi). The one-sidedness index *e* in the epidermal strips treated with 200 ppm | 0 ppm was smaller than that observed under 700 ppm | 0 ppm (Fig. 2b-iv,-v and-vi). Under CO_2_ concentrations of 700 ppm | 400 ppm or 400 ppm | 700 ppm, chloroplasts tended to be distributed to the exterior and the interior side which had the higher CO_2_ concentration (Fig. 2b-vii,-viii, c-vii and-viii).

### Absence of CO_2_-tactic chloroplast movement in darkness in *P. patens* phyllids

The overnight dark incubation induced the anticlinal positioning of chloroplasts (Fig. 3a), the typical dark position of chloroplasts in moss phyllids (Senn 1908; Suetsugu et al. 2017). The one-week dark incubation, however, relaxed this dark positioning of chloroplasts and a considerable number of chloroplasts were positioned along periclinal cell surfaces (Fig. 3b, and c-i). Phyllids incubated in the dark for one week exhibited CO_2_-tactic chloroplast movements in blue and red light (Fig. 3c-ii to-v). However, one-sided CO_2_ supply in darkness resulted in an even distribution on both periclinal cell surfaces, with no detectable CO_2_-dependent asymmetric chloroplast rearrangement (Fig. 3c-vi and-vii, and Supple. Fig. S8).

### Far red-light effect on CO_2_-induced chloroplast movements

We assessed the red/far-red light competitive effects to examine whether the CO_2_-tactic movements in *P. patens* and *M. polymorpha* in red light are phytochrome dependent. In *P. patens* phyllids, the CO_2_-tactic rearrangement of chloroplasts in red light was inhibited by simultaneous far-red illumination, whereas CO_2_-tactic rearrangement in blue light was unaffected. In *P. patens*, not only one-sided periclinal arrangement but also the red light-induced increase in flatness index *f* was suppressed by far-red light (Fig. 4a and Supple. Fig. S9a). In contrast, in the epidermal strip of *M. polymorpha*, the CO_2_-tactic rearrangement in red light was not inhibited by far-red light (Fig. 4b and Supple. Fig. S9b).

### CO_2_-induced chloroplast movements in prothallus of *A. capillus-veneris*

In overnight dark-incubated prothalli of *A. capillus-veneris*, chloroplasts remained in periclinal positions. When one-sided CO_2_ supply was continued for 3 h in these prothalli in constant low blue light, chloroplasts were distributed evenly along both periclinal walls, and no one-sided arrangement was detected (Fig. 5c-ii and-iii). When one-sided CO_2_ supply was applied under high blue light for 2 h, a light-avoidance response was observed (Fig. 5c-iv and-v). Thereafter, the light level was lowered and maintained for one hour. Then, one-sided periclinal positioning toward the CO_2_-supplied side was observed (Fig. 5a, b, and c-vi and-vii and Supple. Fig. S10). The effect of one-sided CO_2_ supply for 2 h in constant red light (40 or 80 µmol m^-2^ s^-1^, 10 prothallial pieces for each condition) was examined, but no one-sided chloroplast arrangement was evident by visual inspection under microscope (data not shown). The effect of one-sided CO_2_ supply in the dark was not examined.

### CO_2_-induced chloroplast movements in isolated palisade mesophyll cells of *C. benghalensis*

To directly observe the CO_2_ effect on chloroplast movement in isolated mesophyll cells, we devised a single-chamber for microscopy with the long working-distance objective (Suppl. Fig. S12). We performed time-lapse observations of near the frontal surfaces of isolated mesophyll cells of *C. benghalensis* using this chamber and chloroplast movement was quantified by indices *c* and *d* (Fig. 6). In white light at 64 µmol m^-2^ s^-1^, 0 ppm CO_2_ supply was initiated at 0 min and the number of chloroplasts in observer-facing positions decreased by 60 min. Upon switching to 700 ppm CO_2_ at 60 min, the number increased until 120 min. During the second period of 0 ppm-CO_2_ supply from 120 min to 180 min, the number of chloroplasts in observer-facing positions decreased again (Fig. 7a and Suppl. Fig. S13). Chloroplast movements in white light at 64 and 153 µmol m^-2^ s^-1^ were quantified using indices *c* and *d*. The 0―700―0 ppm and 0―300―0 ppm CO_2_ treatment sequences produced a decrease―increase―decrease pattern in both indices (Fig. 7b and c). Conversely, CO_2_ treatments at 700―0―700 ppm and 300―0―300 ppm produced an increase―decrease―increase pattern in both indices (Fig. 7c). CO_2_ supply after its removal increased both indices, whereas CO_2_ removal following its supply decreased them both (Fig. 7d and e).

### CO_2_ dependence of chloroplast photorelocation in mesophyll cells of *C. benghalensis*

We next carried out time-lapse observations examining the effects of changes in PFD on chloroplast movement under different CO_2_ concentrations. When 700 ppm-CO_2_ gas was supplied, indices *c* and *d* changed little in response to the increase in PFD from 5 (LL) to 153 µmol m^-2^ s^-1^ (HL) but decreased in response to the subsequent CO_2_ removal (Fig. 8). Time-lapse observations of chloroplast movements in response to increases in the PFD level were performed at 0, 300, and 700 ppm CO_2_ (Fig. 9a, c, d and e). The absolute values of indices *c* and *d* at t = 90 min differed depending on CO_2_ concentration, being highest at 700 ppm and lowest at 0 ppm (Fig. 9c and d). Notably, high light failed to decrease index *c* at 700 ppm CO_2_, whereas such decrease was evident both at 0 ppm and 300 ppm (Fig. 9d). Moreover, increases in both indices *c* and *d* under low light were statistically significant only at 700 ppm CO_2_ (Fig. 9c and d).

We also examined the effects of changes in CO_2_ concentration under red light at 155 µmol m^-2^ s^-1^ (Fig. 9b, f and g). The values of indices *c* and *d* gradually increased regardless of CO_2_ concentration changes. Because chloroplasts on the frontal and distal cell surfaces could not be distinguished reliably under blue light, we did not perform time-lapse observations of *C. benghalensis* under blue light.

## Discussion

### Discovery of the CO_2_-tactic chloroplast movement in plant phyla beyond the mosses

CO_2_-tactic chloroplast movement under illumination is expected to be advantageous for photosynthesis. This expectation can be explained by a simple mathematical relationship between directed movement of reaction sites and resource-dependent physiological reaction. When the rate of a reaction, *R* = *f*(*S*), increases monotonically with local resource availability *S*: *f*′(*S*) > 0. Displacement of the reaction site by Δ**x** along the resource gradient ∇*S* produces a local change in the rate, Δ*R* ≈ *f*′(*S*)∇*S*· Δ**x**. For positive *S*-tactic movement, ∇*S* · Δ**x** > 0, and therefore Δ*R* > 0. A larger *f′*(*S*) would offer a greater potential benefit in *R* for a given ∇*S* · Δ**x**. This relationship holds for an instantaneous displacement even when resource consumption modifies the concentration field over time. Evaluating the ecological advantage of such movement would also require consideration of its structural and energetic costs. However, when photosynthetic CO_2_ assimilation increases with local CO_2_ availability under illumination, CO_2_-tactic chloroplast movement may locally enhance photosynthesis and potentially confer an ecological advantage. This reasoning also motivates us to examine the light dependence of CO_2_-tactic chloroplast movements. Nevertheless, CO_2_-tactic chloroplast movement in one cell-layered plant tissues had been reported only in phyllids of the mosses. Here we report for the first time that CO_2_-tactic chloroplast movements also occur in liverworts and leptosporangiate ferns.

The chloroplast movements in *M. polymorpha* have been studied for more than a century, and this species now provide well-developed genetic resources for the analysis of this response (Komatsu et al. 2014; Suetsugu et al. 2017). Previous work mainly used 3-day-old gemmaling thalli. To examine the CO_2_-tactic chloroplast movements, we used the air chamber-roof epidermis, a one cell-layered photosynthetic tissue. Although chloroplast photorelocation in *M. polymorpha* is mediated primarily by phototropin and red light alone does not induce it (Komatsu et al. 2014), we observed CO_2_-tactic chloroplast movement in both blue and red light and, unexpectedly, in darkness (Figs. 1, 2 and Suppl. Fig. S5). The velocity of directional chloroplast movement during the light-induced accumulation response in *M. polymorpha* gemmaling cells has been estimated at 0.2–0.4 µm min^-1^ (Nishio et al. 2023), and our preliminary time-lapse observations of chloroplast movements along the periclinal cell surface of air-chamber epidermal cells were also consistent with this range. Considering the cell size of this tissue, a timescale on the order of 10^2^ minutes for establishing a one-sided chloroplast arrangement through CO_2_-tactic movements (Fig. 1) appears feasible.

In *A. capillus-veneris*, both blue light- and red light-induced accumulation and avoidance responses involve photoreceptors (Kadota and Wada 1999; Kagawa et al. 2004; Tsuboi et al. 2007), whereas a photosynthesis-dependent but photoreceptor-independent periclinal arrangement has also been reported (Sugiyama and Kadota 2011). The CO_2_-induced chloroplast movement observed in *A. capillus-veneris* in the present study showed a more complex light dependence. In constant low light, one-sided CO_2_ application to the thalli did not induce CO_2_-tactic movement. However, after the transient light-avoidance response in high light and the subsequent exposure to low light, one-sided CO_2_ application induced the CO_2_-tactic chloroplast movement (Fig. 5). The velocity of directional chloroplast movement during photorelocation in this species has been reported to be 0.3-1.1 *μ*m min^-1^ (Kagawa and Wada 1996; Tsuboi and Wada 2011). Thus, the timescale on the order of 10^1^ minutes for establishing a one-sided chloroplast arrangement through CO_2_-tactic movement (Fig. 5) appears consistent with velocities reported for photorelocation. The photosynthesis-dependent periclinal arrangement, which required 6-11 hours (Sugiyama and Kadota 2011), may be less relevant. Our observations of CO_2_-tactic chloroplast movement in *M. polymorpha* and *A. capillus-veneris* suggests that these species can sense and respond to CO_2_ heterogeneity at subcellular resolution, but their light dependence may not simply reflect the CO_2_- and light-dependence of photosynthetic rate.

### CO_2_-induced chloroplast movements in isolated palisade mesophyll cells of *C. benghalensis*

In C_3_ plants, leaf transmittance changes measured in *T. albiflora* leaves suggested that the high light-avoidance response in blue light was suppressed by CO_2_ supply (Walczak and Gabryś 1981). Leaf transmittance, however, is not determined solely by chloroplast movements (Stahl 1909; Schanderl and Kaempfert 1933; Biebl 1954; Lelątko 1970; Gonzalez et al. 2025). Consequently, direct microscopic time-lapse observation is required for further study. Nevertheless, manipulation of CO_2_ concentrations within complex, epidermis-covered leaf tissue remains technically challenging. Direct microscopic observation of isolated mesophyll cells or protoplasts (Augustynowicz et al. 2001; Kong et al. 2013) offers a viable alternative for studying chloroplast movements in response to CO_2_. Our previous unpublished observations motivated the present single chamber observations, and in the present study, we initially attempted to observe CO_2_-induced chloroplast movements using the leaf mesophyll protoplasts prepared from *A. thaliana*. However, long-term continuous illumination, particularly with blue light, impaired cell viability. Through testing several plant materials, we found that the mesophyll cells isolated from the young leaves of *C. benghalensis* consistently retained chloroplast motility for up to 10 hours.

Using isolated leaf mesophyll cells of *C. benghalensis*, CO_2_-induced chloroplast movements were directly observed. CO_2_ increased chloroplast occupancy of the observer-facing positions, whereas CO_2_ removal enhanced the lateral positioning, resembling the light-accumulation and -avoidance responses. High CO_2_ concentration suppressed the high light-avoidance response (Figs. 7–9). Furthermore, we found that the low light-accumulation responses were suppressed by CO_2_ removal and enhanced by high CO_2_ (Figs. 8c, d, 9c and d), an effect that has not been reported previously. These findings suggest that, in C_3_ angiosperms, high CO_2_ does not merely inhibit chloroplast motility as a nonspecific anesthetic effect (Senn 1908) but, instead, induces stimulation-specific accumulation and avoidance responses. Although the velocity of chloroplast movements in *C. benghalensis* has not been reported, photorelocation in *T. albiflora* has been observed to occur on a timescale of 10^1^ minutes (Walczak and Gabryś 1981). Furthermore, considering the reported photorelocation velocities of approximately 0.2- 1.0 *μ*m min^-1^ in *A. thaliana* (Tsuboi et al. 2009; Kong et al. 2013), the timescale of chloroplast movements observed in *C. benghalensis* in this study appears broadly consistent with that of photorelocation. Comparing the time courses of a change in index *c* or *d*, the CO_2_-induced change appeared to require approximately twice as long as photorelocation (Figs. 7–9). This suggests that CO_2_-induced chloroplast movements may be slower than photorelocation in this species.

In the present study, we could not determine whether *C. benghalensis* exhibits CO_2_-tactic chloroplast movement because, although the external CO_2_ concentration surrounding the entire cell could be controlled, a CO_2_ concentration gradient with defined boundary concentrations across the cell could not be established in our present single-chamber experimental system. Addressing this question will require independent control of the CO_2_ concentrations imposed on both opposite sides of a single cell. Recently, we found that the mesophyll cells of *C. benghalensis* could be peeled from the gel as a one cell-thick sheet, in which the cells appear to remain connected by secreted polysaccharides. This artificial cell sheet should provide a useful experimental system for investigating CO_2_-tactic chloroplast movement in this species in future double-chamber studies.

### Diversity in light dependence of CO_2_-induced chloroplast movements

As discussed in Section 4.1, the potential photosynthetic benefit of CO_2_-tactic chloroplast movement is expected to depend on illumination, because photosynthesis depends on both CO_2_ availability and light intensity, which interactively influence photosynthetic rates. Most CO_2_-induced chloroplast movements identified to date are indeed light dependent, suggesting a conceptual framework in which CO_2_ signaling may be integrated with the chloroplast photorelocation machinery. The photorelocation-integrated model is analogous to the low temperature-avoidance response (Senn 1908), in which temperature alters phototropin-mediated light sensing rather than providing an independent directional cue (Fujii et al. 2017). Likewise, the apparent CO_2_-tactic movement could result from modulation of photorelocation signaling. In this scenario, the direction of chloroplast movement is determined directly by photorelocation, which is enhanced and/or suppressed by the local subcellular CO_2_ environment (Fig. 10B).

**Fig. 10.**
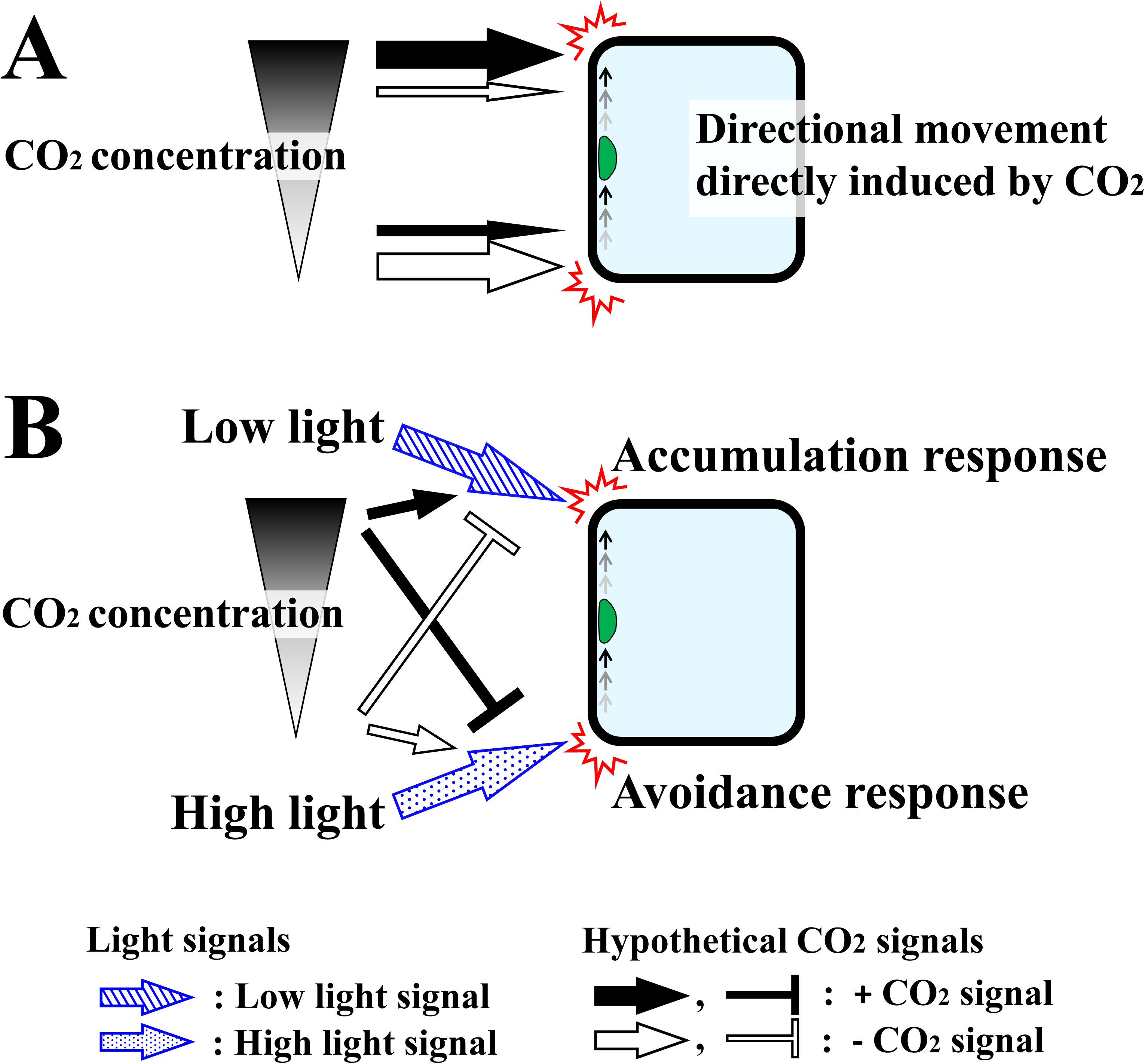
Hypothetical models of CO_2_ effect on chloroplast movements. **(A)** Direct induction of chloroplast movements by CO_2_ signaling. **(B)** Indirect CO_2_ response of chloroplast movements through modulation of photorelocations. Hypothetical CO_2_ signals consistent with the current observation of chloroplast movements in land plants are illustrated. Their existence and relevance remained to be verified by further studies.

Alternatively, CO_2_ signals may directly regulate chloroplast motility independently of photorelocation signaling, thereby exhibiting CO_2_-tactic movements. In this scenario, high CO_2_ signals may function as an accumulation signal, whereas CO_2_-removal signals may function as an avoidance signal for chloroplast movement (Fig. 10A). These models are not mutually exclusive, and their relative contributions may differ among species and tissues. The light-independent CO_2_-tactic movements observed in *M. polymorpha* may represent the direct CO_2_-regulated directional movement of chloroplasts. Interaction between CO_2_ signaling and phototropin pathways in the dark, however, cannot be excluded, given that *phototropin* mutants failed to exhibit the anticlinal dark rearrangement (Komatsu et al. 2014). Considering CO_2_ diffusion, more respiratory CO_2_ is likely to be sustained near the anticlinal positions in darkness. Hence, the light-independent CO_2_-tactic movement may also contribute to the anticlinal dark arrangement. Notably, during the three-day dark incubation, plants were immersed in liquid medium in this study. This condition may have reduced intracellular CO_2_ heterogeneity, potentially explaining the absence of a clear anticlinal dark rearrangement.

We previously reported the CO_2_-tactic chloroplast movement in *P. patens* phyllids in both blue and red light. Since the movement observed in red light was sensitive to DCMU, it was suggested to depend on photosynthetic activity (Sugiyama and Terashima 2023). The red light-induced photorelocation in protonemata of *P. patens* cultured in red light was reported to depend on the red/far red-light receptor, phytochrome (Kadota et al. 2000; Kasahara et al. 2004; Jaedicke et al. 2012). In the present study, we found that far-red light inhibited the CO_2_-tactic movement in red light, suggesting the involvement of phytochrome in the CO_2_-induced movement as well (Fig. 4). This possibility could be further examined using phytochrome-deficient mutants of *P. patens*. Interestingly, red light-dependent chloroplast movements in both *P. patens* and *Vallisneria* spp. (Dong et al. 1995) exhibit DCMU sensitivity and evidence of phytochrome involvement, implying a close relationship between photosynthetic activity and phytochrome signaling in the regulation of chloroplast movements.

In *P. patens* kept in the dark overnight, chloroplasts were exclusively distributed along anticlinal walls. Thus, the CO_2_-tactic chloroplast movements could hardly be assessed in the dark by the present method and could not be examined in our previous study (Sugiyama and Terashima 2023). We found that the anticlinal chloroplast positioning was relaxed after prolonged treatment in the dark. Taking advantage of this observation, we confirmed that one-sided CO_2_ supply had no effect on chloroplast movement in the dark, even when chloroplasts were in periclinal positions in *P. patens*. (Fig. 3). The CO_2_-tactic chloroplast movement was shown to be exclusively light-dependent, favoring the photorelocation-integrated model for CO_2_ signaling in *P. patens* (Fig. 10B).

One possible explanation for the light dependence of the CO_2_ effect in *A. capillus-veneris* (Fig. 5) is morphological constraints on chloroplast movements. During photorelocation, chloroplasts tend to move toward nearby favorable positions and are unable to traverse less favorable regions to reach the globally optimal positions (Senn 1908; Tsuboi and Wada 2013). The large cells in prothalli of *A. capillus-veneris* form a cell sheet approximately twice as thick as the other one cell-layered plant tissues examined in the present study. In such a thick cell sheet, a long distance along anticlinal cell surfaces may act as a barrier to chloroplast movement. Given that the CO_2_-tactic movement required prior induction of the light-avoidance response (Fig. 5), the avoidance response may increase the mobility of chloroplasts to reach positions that are more favorable for CO_2_ acquisition. This possibility suggests a new function of the light-avoidance response beyond photoprotection (Kasahara et al. 2002; Sztatelman et al. 2010), predicting that a transient light-avoidance response could increase the subsequent nonstomatal CO_2_ diffusion conductance. Alternatively, the large cell size might generate only shallow intracellular CO_2_ gradients. High light would accelerate photosynthetic CO_2_ consumption, steepening CO_2_ gradients, and thereby enhancing CO_2_ signaling.

Due to technical limitations, we could not evaluate CO_2_ responses in *C. benghalensis* under blue light or in darkness. However, since CO_2_ responses occurred exclusively in white light, with no effect observed under red light (Figs. 7-9), the CO_2_-effect on chloroplast movement is likely blue-light dependent in this species. Interestingly, a comparable phenomenon has been reported in C_4_ plants, where the aggregation response shows blue light-dependent CO_2_ sensitivity. Taken together, these observations suggest that CO_2_ effects on chloroplast movement are closely associated with the blue light-induced photorelocation in angiosperms.

### How does the CO_2_-induced chloroplast movement work in living plant tissues *in natura*?

We examined haploid photosynthetic tissues of *M. polymorpha*, *P. patens* and *A. capillus-veneris*, as well as diploid photosynthetic mesophyll cells of *C. benghalensis*. In the context of photosynthesis, an important difference between the haploid and diploid generations is the presence of a well-differentiated epidermis (Gifford and Foster 1989; Proctor 2013). This difference fundamentally alters the CO_2_ environment experienced by photosynthetic cells.

In the diploid generation, mesophyll cells are enclosed within an epidermis. Mesophyll tissues are ventilated through intercellular spaces connected to substomatal cavities, and their CO_2_ environment is regulated by stomatal apertures (Lambers et al. 2008). In the haploid generation lacking the differentiated epidermis, photosynthetic parenchymal tissues are usually exposed directly to the external atmosphere and possess thicker cell walls (Hanson et al. 2013). Moreover, haploid photosynthetic tissues usually lack intercellular spaces initially formed by the splitting of inner cell mass, which is common in diploid mesophyll tissues (Avery Jr 1933; Maksymowych 1973). Environmental liquid water such as rain droplets can occasionally coat these tissue surfaces directly, altering the CO_2_ availability (Williams and Flanagan 1996). The diploid generation of aquatic and rheophytic plants sometimes lacks intercellular spaces and stomata, and develops chloroplasts in epidermal cells even in seed plants (Lambers et al. 2008; Colmer et al. 2011), showing a haploid-like configuration. This adaptive syndrome to submerged habitats with restricted CO_2_ availability is exemplified by the comparison among *Hymenasplenium* species fern fronds. Moreover, epidermal chloroplasts in these rheophytic species took periclinal arrangements along the exterior surface, while in the related terrestrial species, they were positioned along the interior surface exposed to intercellular spaces (Murakami et al. 1998; Murakami 1995). Since chloroplast rearrangement also appears to be a part of this adaptive syndrome, the CO_2_ responsiveness of chloroplast movements within *Hymenasplenium* species is particularly interesting to investigate.

Among the haploid tissues, *M. polymorpha* has a relatively complex anatomy. The air chamber contains assimilatory filaments and is open to the external environment *via* an air pore (Suppl. Fig. S1a-1, b-1). This tissue organization resembles that of the diploid generation of vascular plants. It would represent an evolutionary analogy rather than homology (Apostolakos et al. 1982; Ishizaki et al. 2013). Nevertheless, the CO_2_ environment of assimilatory filaments may be comparable to that experienced by mesophyll cells of vascular plant leaves. It is therefore of interest whether the CO_2_-tactic chloroplast movement contributes to the epistrophe reported in this liverwort (Senn 1908). The exterior surface of the air-chamber roof is exposed to the external atmosphere, while the inner surface faces the intercellular space of air chamber. The gradient of CO_2_ concentration between inside and outside of the air-chamber roof is expected to reverse diurnally because of photosynthesis and respiration. Although its ecological significance remains unclear, the CO_2_-tactic chloroplast movement in the dark may facilitate assimilation of respiratory CO_2_ remaining in the air chambers in the early morning.

Phyllids of *P. patens* and prothalli of *A. capillus-veneris* have one cell-layered, filmy structures. Despite their structural simplicity, their growth forms differ considerably. The former phyllids make dense colonies, in which environmental liquid water can be retained among phyllids (Suppl. Fig. S1a-2). Individual phyllids may occasionally be covered on either or both surfaces by water that inhibits CO_2_ diffusion. As a result, within phyllid laminar cells, the CO_2_ gradient is likely to become inverted frequently. The light-dependent CO_2_-tactic chloroplast movement may accommodate such transient CO_2_ heterogeneity. In contrast, the water-repellent fern prothallus typically grows as a solitary, flat thallus on the soil surface (Suppl. Fig. S1a-3). The CO_2_ gradient in prothallial cells is therefore expected to be less variable, potentially reducing the importance of CO_2_-tactic chloroplast movement for optimizing CO_2_ assimilation. Low CO_2_ availability would increase chloroplast susceptibility to photodamage, suggesting that CO_2_-tactic chloroplast movement in this plant may play a more important role in photoprotection of chloroplasts under higher light intensity.

Diploid leaf mesophyll cells of *C. benghalensis* are enclosed by the epidermis bearing stomata. Because the epidermis separates mesophyll cells from environmental water, their CO_2_ availability is not directly influenced by occasional and partial coating of cell surfaces by water, but stomata instead regulate temporal atmospheric CO_2_ availability at the whole mesophyll tissue level. By increasing light absorption under high CO_2_ and reducing it under CO_2_ limitation, CO_2_-induced chloroplast movements may function to coordinate light harvesting with CO_2_ availability. If *C. benghalensis* can sense CO_2_ heterogeneity at subcellular resolution, the CO_2_ response may also contribute to the chloroplast epistrophe arrangement, which is still remained to be experimentally clarified.

In the present study, CO_2_-induced chloroplast movements differed in light dependence, ranging from light-independent movement to strictly or conditionally light-dependent responses. As discussed above, the spatial and temporal heterogeneity of CO_2_ availability is likely to vary considerably according to tissue organization and growth form. Our study examined only a small fraction of the diversity of land plants, and further variation in CO_2_-induced chloroplast movements may be revealed by examining other tissue types, developmental stages, and growth conditions, even within the species investigated here. Nonetheless our findings suggest that the CO_2_-induced chloroplast movements and their dependence on light have diversified among land plants, possibly reflecting adaptation to the anatomical context in which illuminated photosynthetic cells experience such CO_2_ heterogeneity.

## Supplementary materials

Supplementary Figures (Suppl. Figs. S1–S13) are provided in the attached PDF file (SupplFigures261031.pdf).

## Acknowledgement

This paper is dedicated to the memory of Professor TAKAGI, Shingo. We thank Mr. ISHIDA, Yasuhiro for sharing unpublished data and for many valuable discussions. *C. benghalensis* plant was originally provided by Professor KINOSHITA, Toshinori at Nagoya University.

## Author contributions

TS conceived the research plan. TS and IT designed the double-chamber experiments. TS and ST designed the single-chamber experiments. YS instructed TS in experimental techniques and time-lapse observations. TS performed all plant experiments and data analyses. All authors contributed to the manuscript.

## Declarations

### Data availability statement

The data supporting the findings of this study are available from the corresponding authors upon reasonable request.

### Ethical approval

This article does not contain any studies involving human participants or animals performed by any of the authors.

## Suppl. Figures

**Suppl. Fig. S1.**
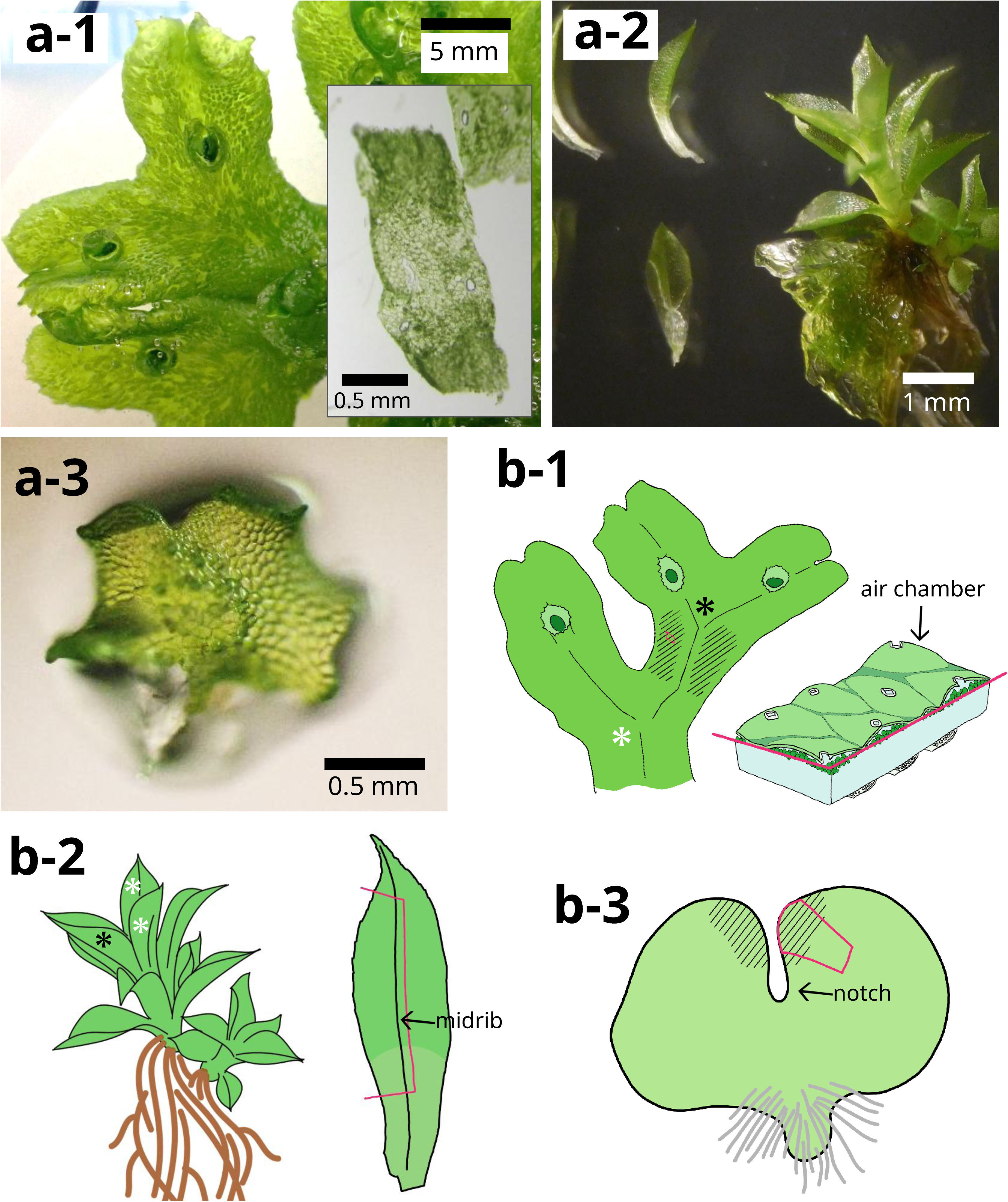
Preparations of one cell-layered plant materials for double-chamber experiments. **(a)** Photographs of plant materials. (**a-1**), Thallus of *M. polymorpha* with an inset showing a peeled strip of air chamber roof epidermis; (**a-2**) Shoot of *P. patens* and detached phyllids; and (**a-3**) prothallus of *A. capillus-veneris* viewed from the ventral (lower) side showing some antheridia. **(b)** Illustrations of sampling procedures of monolayer plant tissues. (**b-1**) A thallus of *M. polymorpha* with black and white asterisks mark the first and second bifurcations of the thallus. The hatched regions indicate the part used for the experiment. A rectangular piece of tissue was excised, and its air-chamber roofs were peeled off as an epidermal strip, using a thin, sharp razor blade, as marked by the red lines. (**b-2**) A *P. patens* plant with black and white asterisks indicating the phyllids used for the experiment. The phyllid with the black asterisk is the largest phyllid on the shoot. The isolated phyllid was cut as shown by red line retaining adaxially keeled midrib. (**b-3**) A prothallus of *A. capillus-veneris* showing the hatched areas indicating the parts used for the experiment. Dorsiventrality was distinguished by the presence of rhizoids. A plant material was excised as shown by the red line.

**Suppl. Fig. S2.**
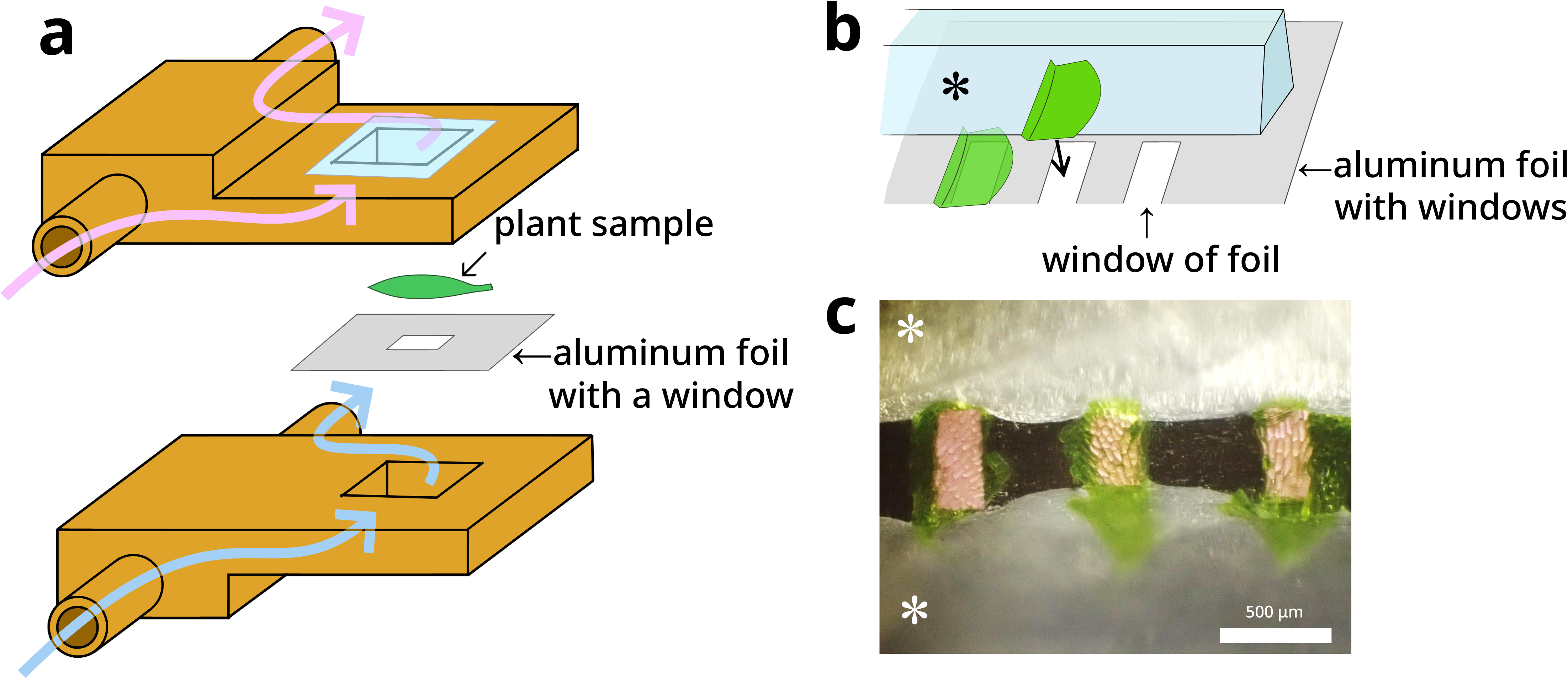
The double-chamber system. **(a)** Schematic diagram of the double-chamber system showing gas flow in the half chambers and the installation of plant samples. **(b)** Plant samples attached to rectangular windows cut into a sheet of aluminum foil, which was then sandwiched between the two half-chambers (see **a**). **(c)** Prothalli of *A. capillus-veneris* attached to the windows in the aluminum foil. Two agar gel blocks (*) placed at the short ends of the plant samples served as water reservoirs (**b** and **c**). The ventral side is visible in the foreground. Scale bar = 500 μm (**c**). See Sugiyama and Terashima (2023) for details.

**Suppl. Fig. S3.**
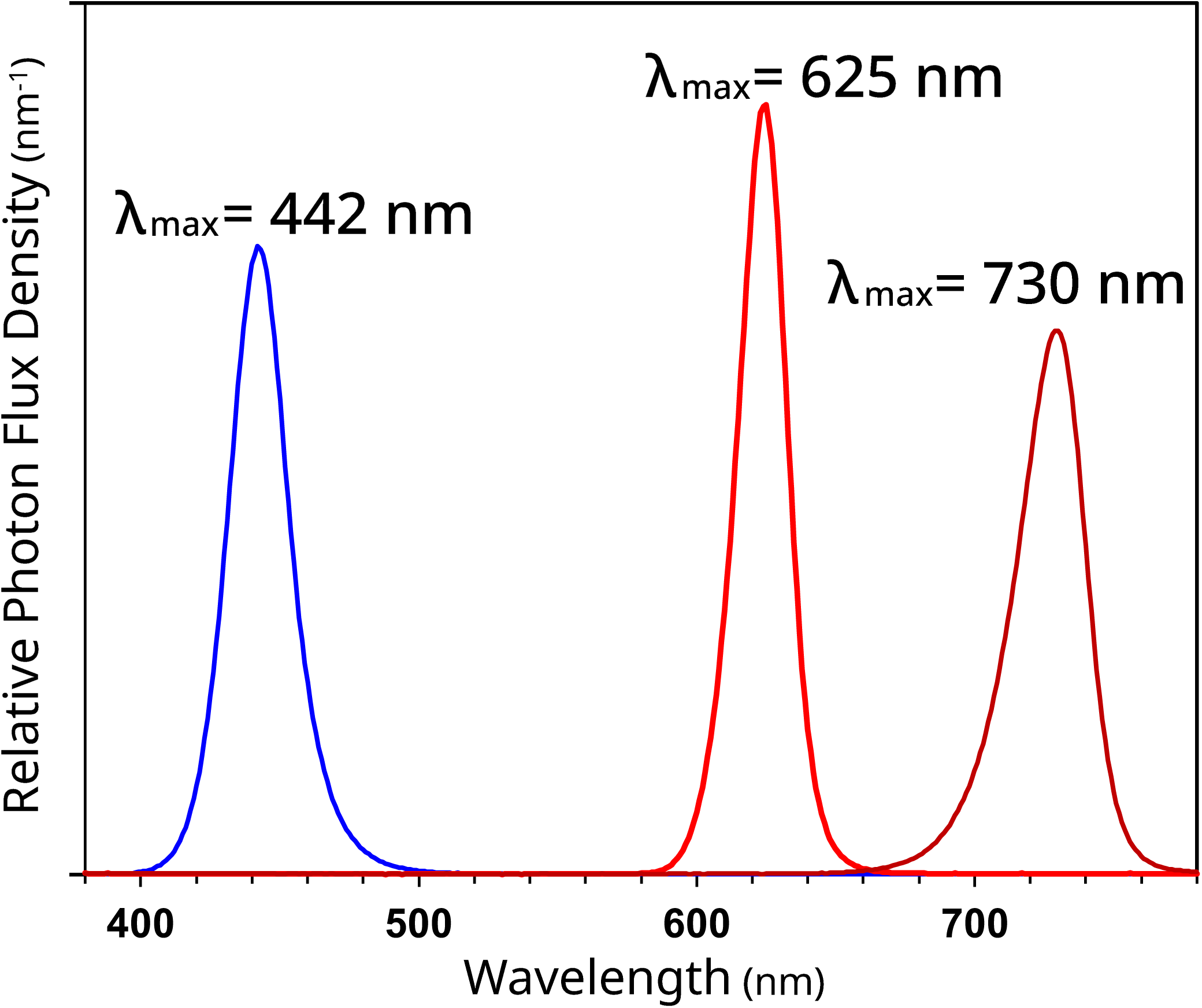
Spectra of monochromatic blue, red and far-red LEDs. The spectra of PFD emitted from LEDs used in the double-chamber experiments.

**Suppl. Fig. S4.**
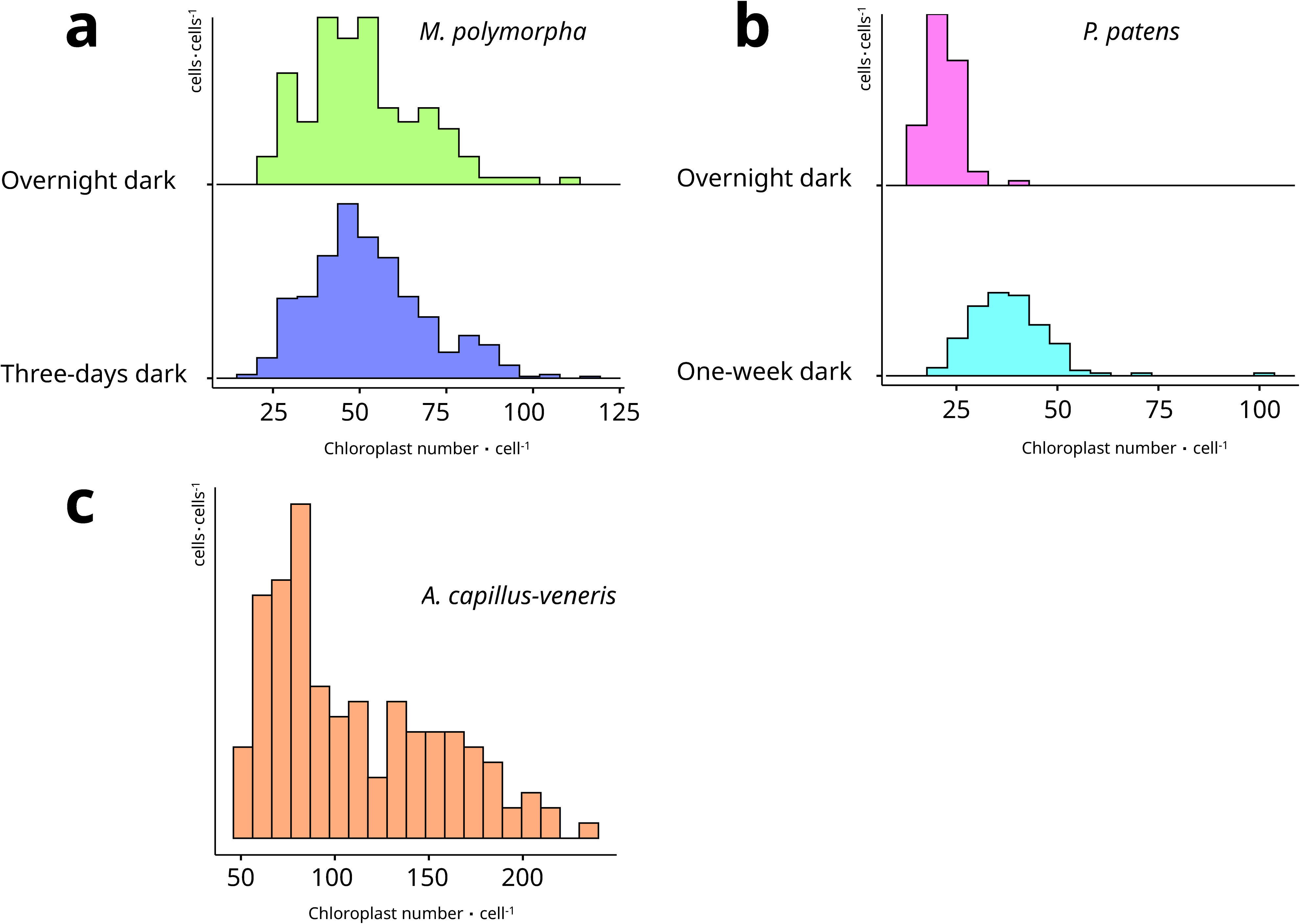
Distribution of chloroplast numbers in photosynthetic cells. Histograms showing the distributions of cells containing exact numbers of chloroplasts in *M. polymorpha* (**a**), *P. patens* (**b**), and *A. capillus-veneris* (**c**). The mean numbers of chloroplasts per cell, counted for the dataset presented in this paper, were as follows. **(a)** *M. polymorpha* after overnight dark incubation, 51.1 ± 16.2 (mean ± SD; *n* = 145 cells); and after three-day dark incubation, 52.7 ± 16.5 (*n* = 544). **(b)** *P*. *patens* after overnight dark incubation, 21.7 ± 4.29 (*n* = 81); and after one-week dark incubation, 38.1 ± 10.3 (*n* = 140). **(c)** *A. capillus-veneris*,110.6 ± 44.7 (*n* = 141). One-week dark incubation increased the number of chloroplasts in laminar cells in *P. patens* phyllids.

**Supple. Fig. S5.**
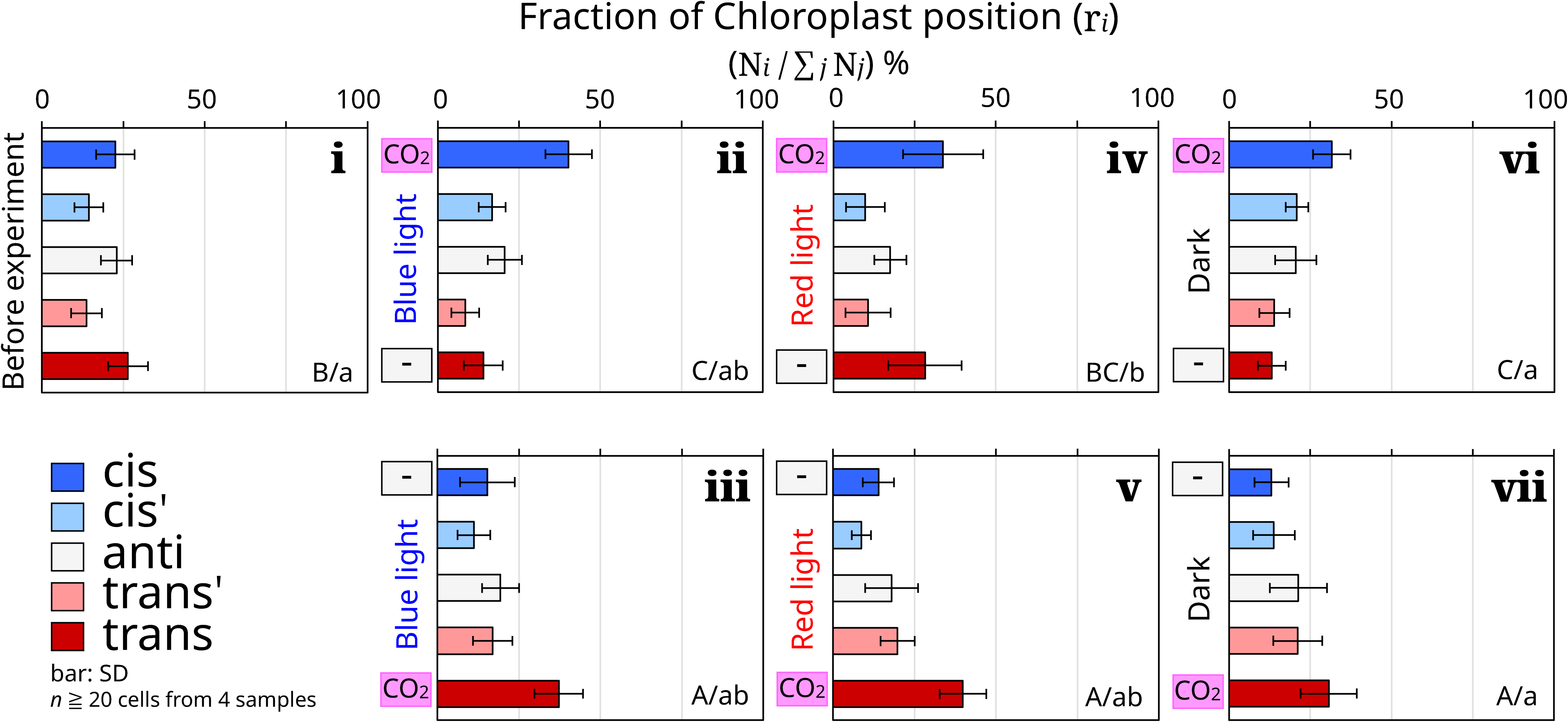
CO_2_-tactic chloroplast movements in *M. polymorpha* epidermis after overnight dark incubation. Chloroplast arrangements after the 2-h double-chamber experiments are shown using positional fractions (*r*ᵢ). Differences in indices *e* and *f* were both statistically significant (*P* < 0.001, Kruskal-Wallis test); different letters indicate significant differences (*P* < 0.01, DSCF) as in Fig. 1.

**Suppl. Fig. S6.**
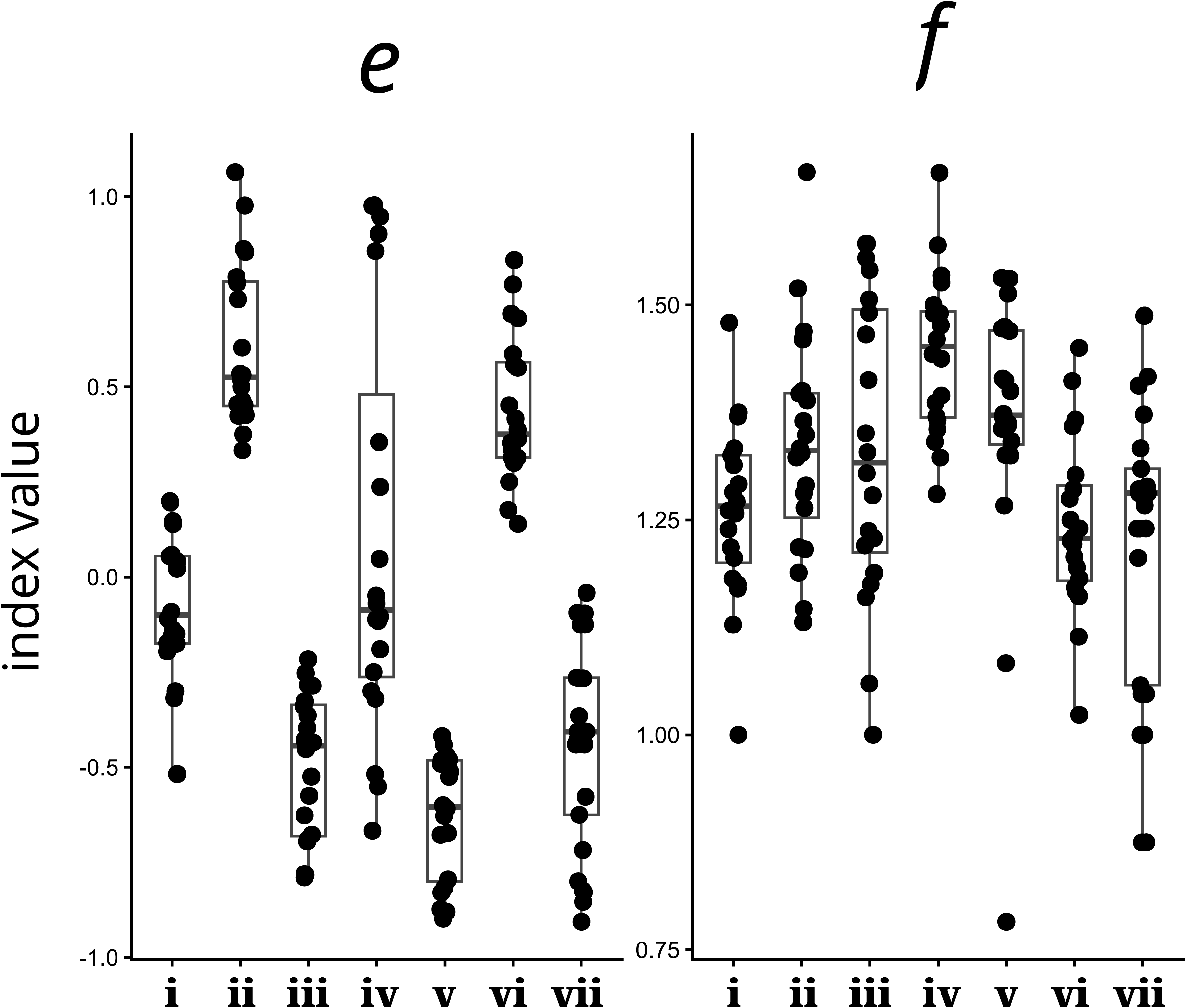
Indices *e* and *f* of CO_2_-tactic chloroplast movements in *M. polymorpha* epidermis after overnight dark incubation. Indices *e* and *f* calculated from the chloroplast arrangements shown in **Suppl. Fig. S5** are presented as box plots. Each black circle represents a cell. The Roman numerals below the box plots correspond to the experimental conditions indicated by the same numerals in **Suppl. Fig. S5**.

**Suppl. Fig. S7.**
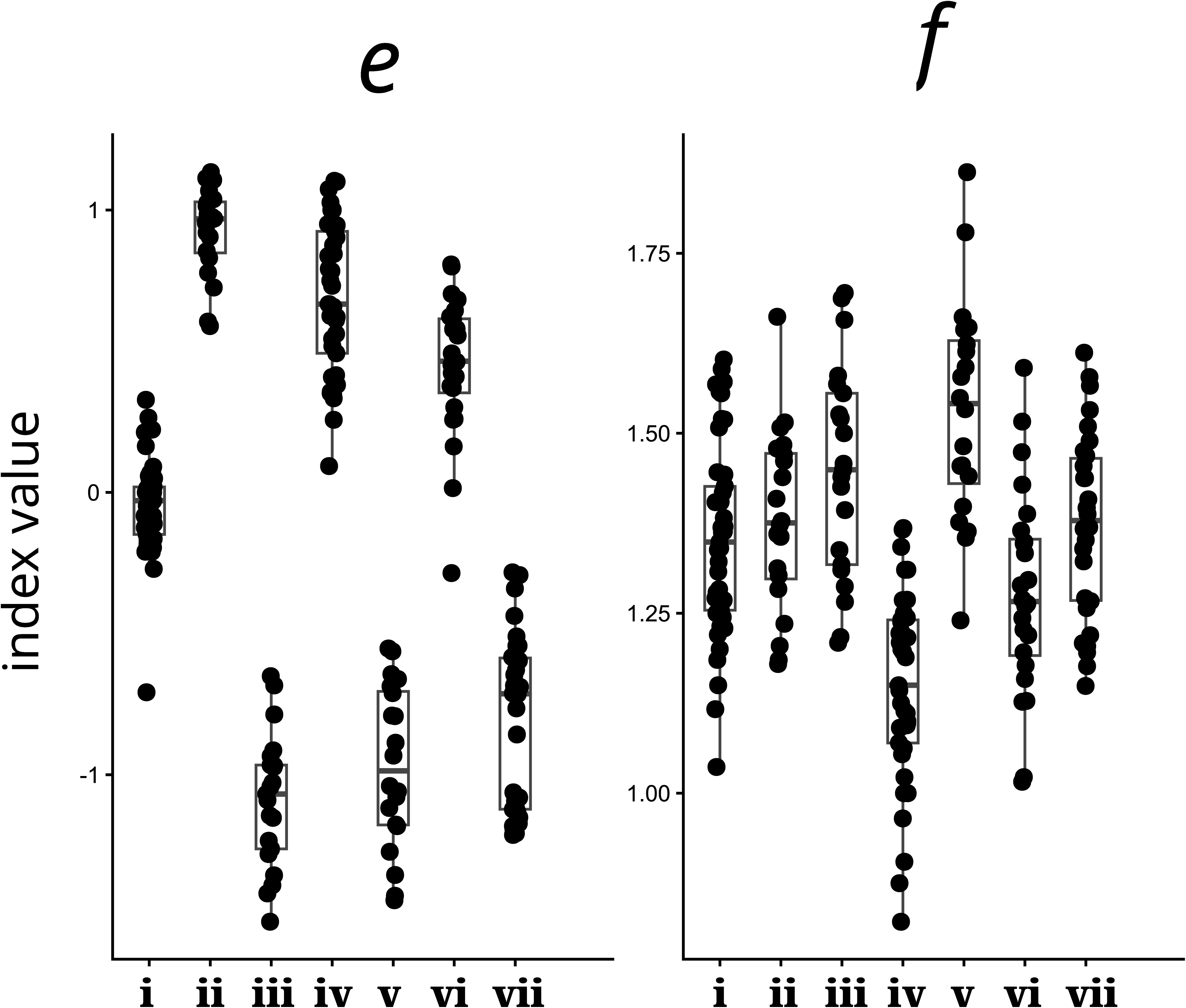
Indices *e* and *f* of CO_2_-tactic chloroplast movements in *M. polymorpha* epidermis after three-day dark incubation. Indices *e* and *f* calculated from the chloroplast arrangements shown in Fig. 1e are presented as box plots. Each black circle represents a cell. The Roman numerals below the box plots correspond to the experimental conditions indicated by the same numerals in Fig. 1e.

**Suppl. Fig. S8.**
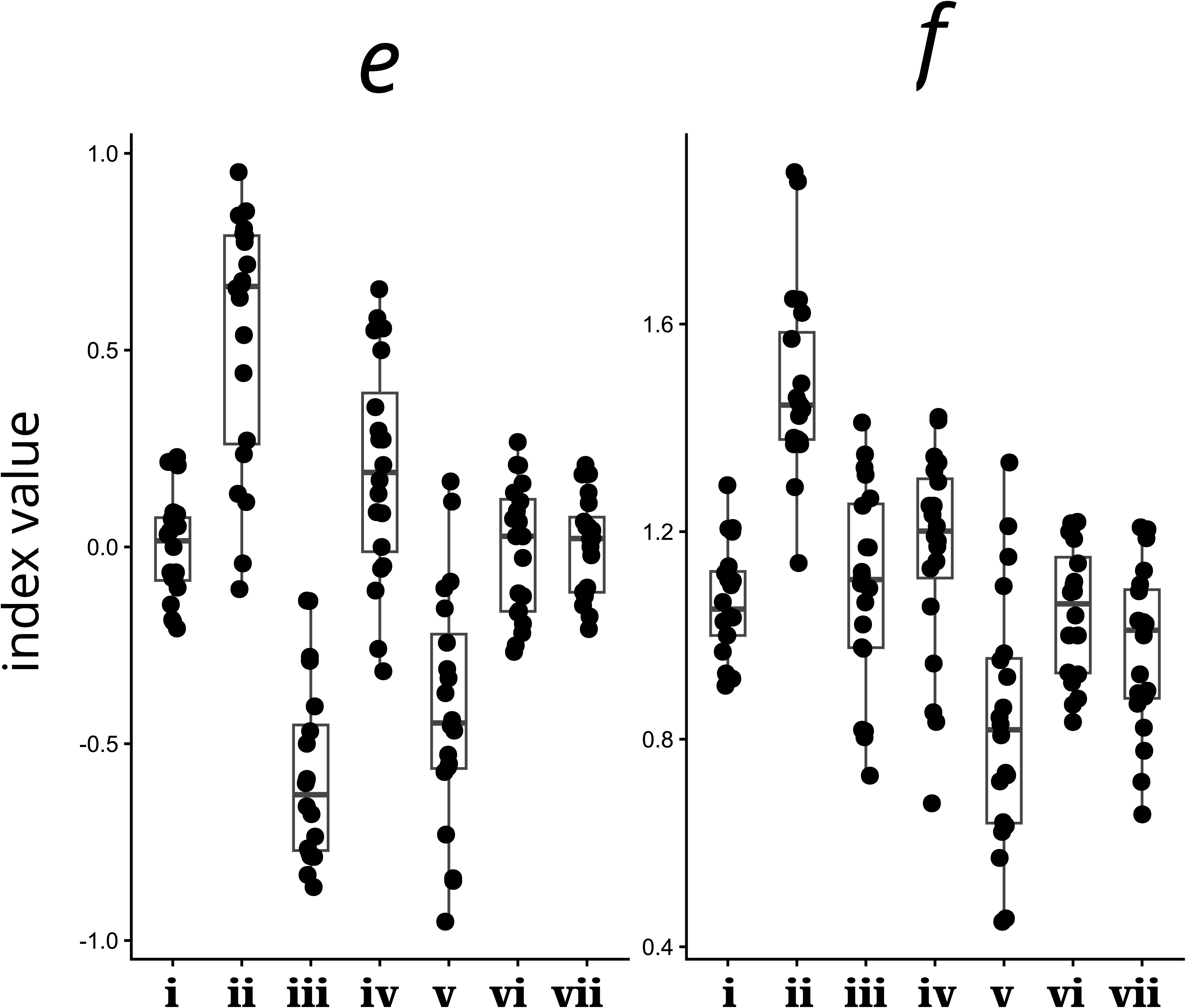
Indices *e* and *f* of CO_2_-tactic chloroplast movements in *P. patens* phyllids after one-week dark treatment. Indices *e* and *f* calculated from the chloroplast arrangements shown in Fig. 3c are presented as box plots. Each black circle represents a cell. The Roman numerals below the box plots correspond to the experimental conditions indicated by the same numerals in Fig. 3c.

**Suppl. Fig. S9.**
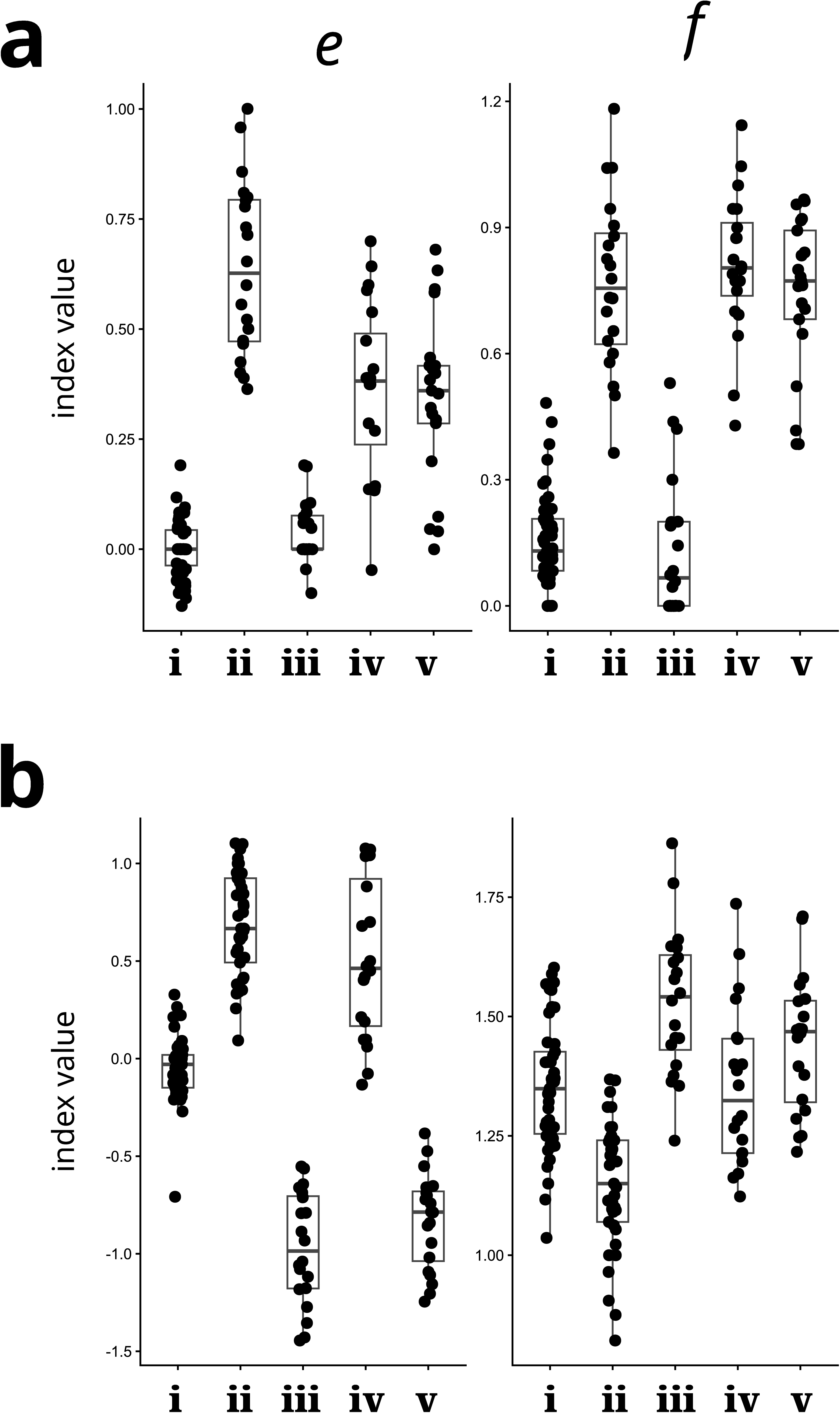
Indices *e* and *f* for evaluating the effects of FR light on CO_2_-tactic chloroplast movements in *P. patens* and *M. polymorpha*. **(a, b)** Indices *e* and *f* calculated from the chloroplast arrangements in Fig. 4a (*P. patens*) and Fig. 4b (*M. polymorpha*), respectively, are presented as box plots. Each black circle represents a cell. The Roman numerals below the box plots correspond to the experimental conditions indicated by the same numerals in Fig. 4.

**Suppl. Fig. S10.**
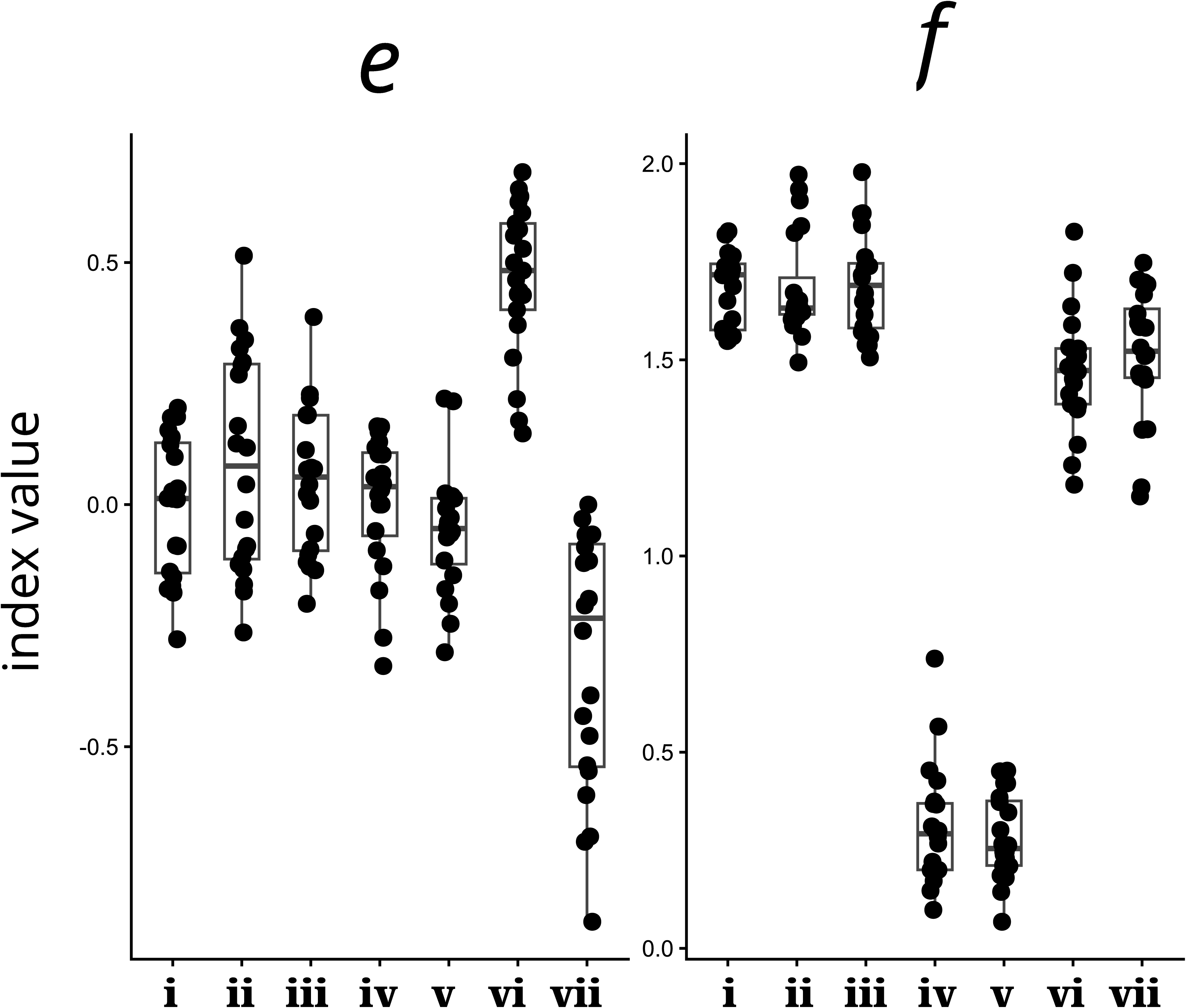
Indices *e* and *f* of CO_2_-tactic chloroplast movements in prothalli of *A. capillus-veneris*. Indices *e* and *f* calculated from the chloroplast arrangements shown in Fig. 5c are presented as box plots. Each black circle represents a cell. The Roman numerals below the box plots correspond to the experimental conditions indicated by the same numerals in Fig. 5c.

**Suppl. Fig. S11.**
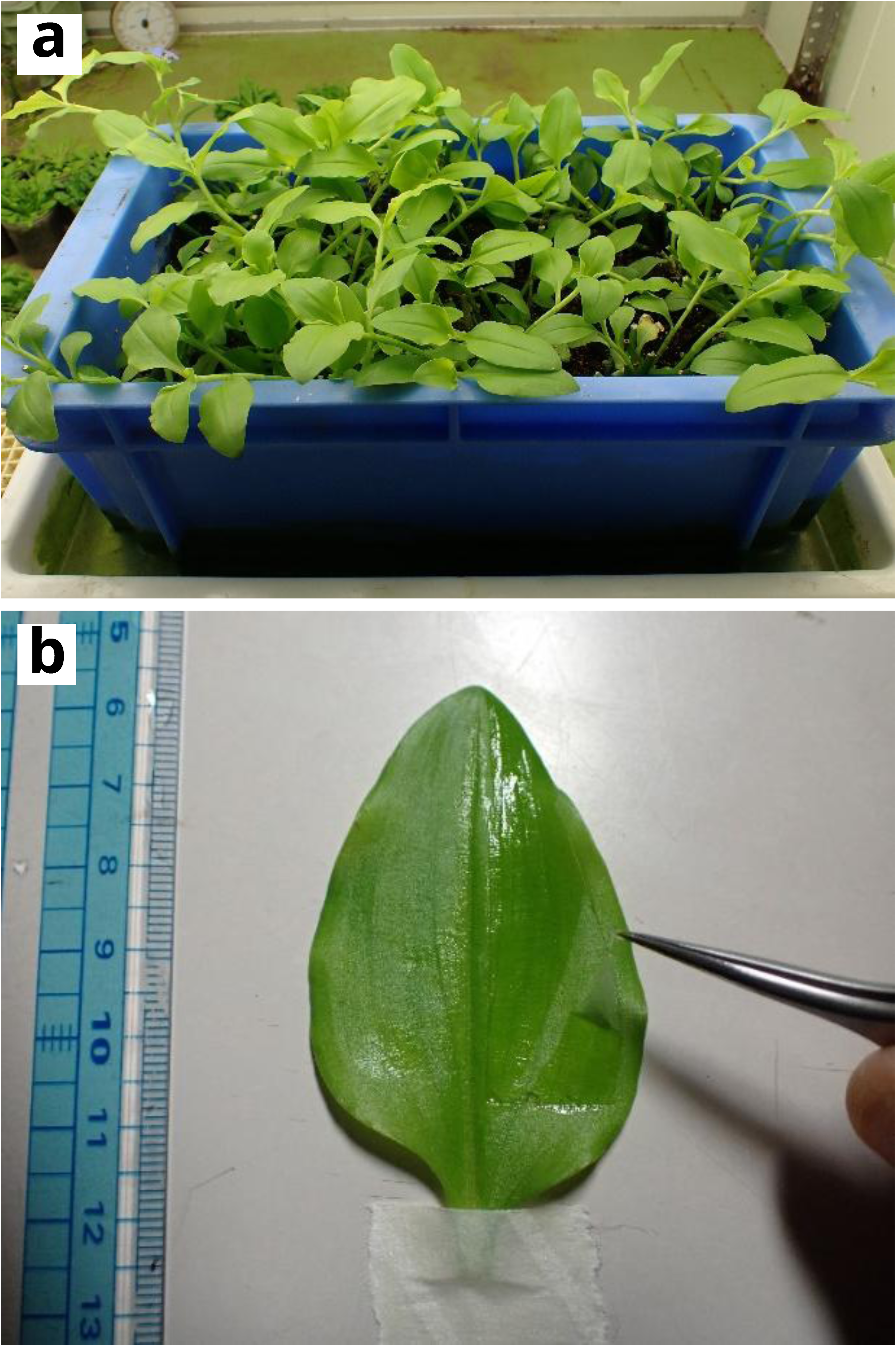
Preparation of *C. benghalensis* mesophyll samples. **(a)** *C. benghalensis* plants grown in a growth chamber and used for experiments. **(b)** Removal of the adaxial epidermis of a *C. benghalensis* leaf with tweezers. To prepare palisade mesophyll cells, we removed the adaxial epidermis.

**Suppl. Fig. S12.**
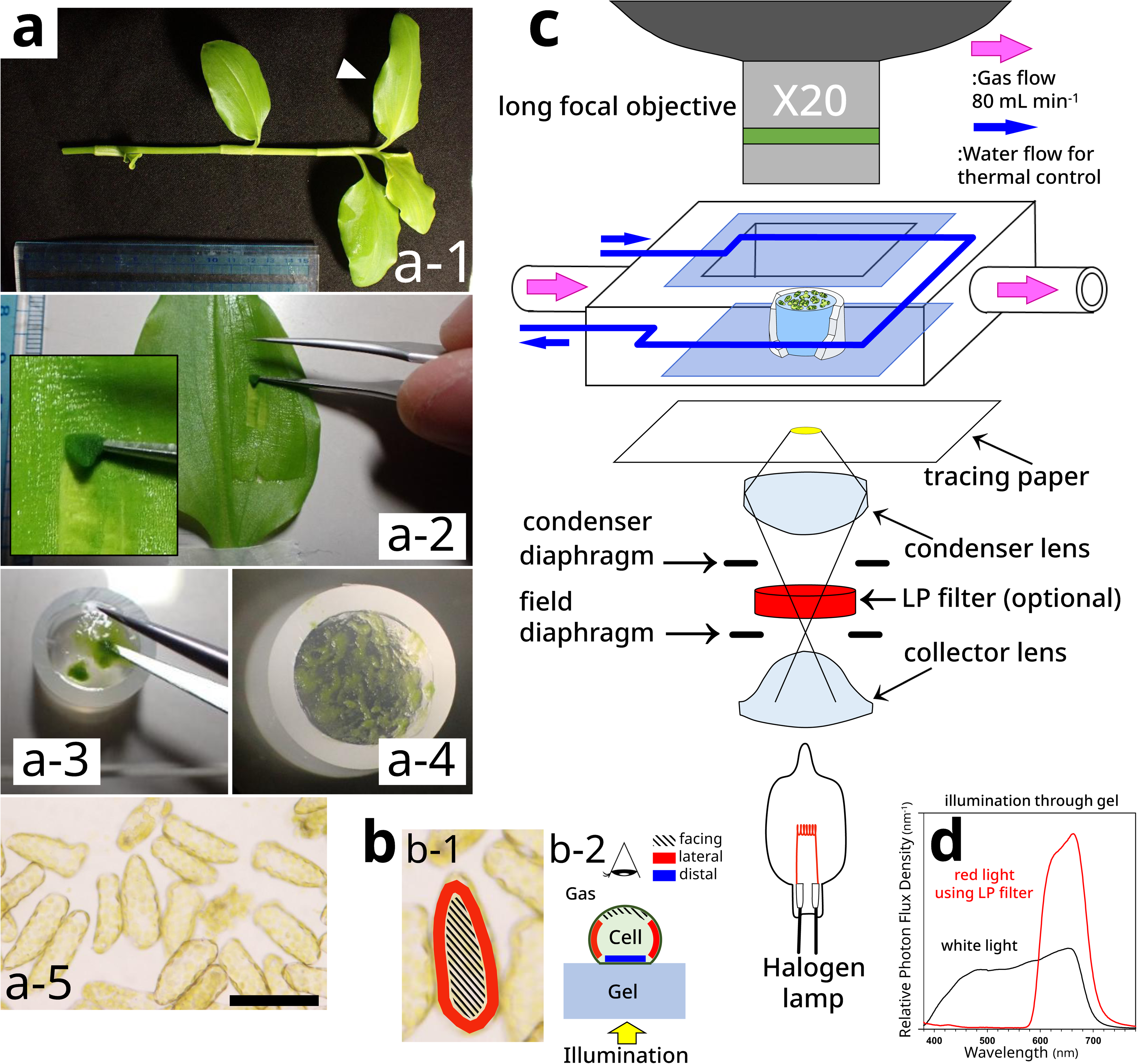
Experimental setup for the time-lapse observation of chloroplast movements using the single-chamber system. **(a)** Procedure for cell isolation from *C. benghalensis* leaves. **(a-1),** A *C. benghalensis* shoot with an arrowhead indicating the youngest mature leaf used for the experiment. **(a-2),** The adaxial epidermis was peeled from the leaf, and adaxial mesophyll cells were gently scraped off using tweezers. **(a-3),** The cells were mounted on the top surface of the gel with buffer. **(a-4),** Isolated cells spread over the gel surface. **(a-5),** Appearance of isolated cells under the microscope. Scale bar = 100 μm. **(b)** Chloroplast positional categories based on visibility under the upright microscope. **(b-1),** The facing position corresponded to the central area of the cell (hatched), while the lateral position was near the cell periphery (red). The distal position was distinguishable because chloroplasts in this position were not visible in the same focal plane under white light. **(b-2),** Diagram illustrating the facing (hatched), lateral (red), and distal (blue) chloroplast positions under the experimental conditions. The term “lateral” in this study differs from its conventional use in plant anatomy. **(c)** Experimental system for the time-lapse microscopy using the single chamber. **(d)** Spectra of the white light and LP-filtered red light used in the experiments.

**Suppl. Fig. S13.**
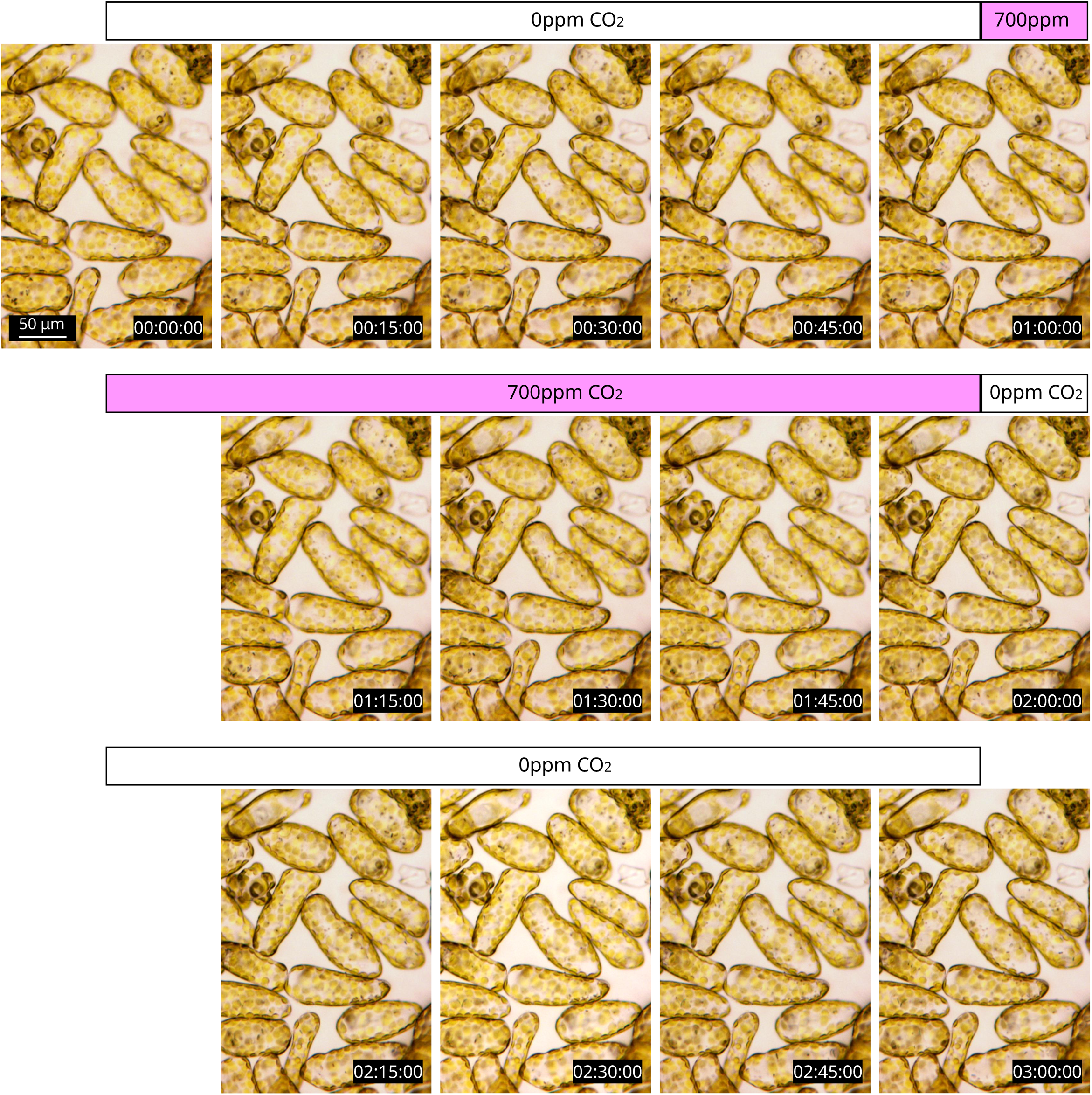
Time-lapse observation of CO_2_-induced chloroplast movements in isolated palisade mesophyll cells from *C. benghalensis*. Time-lapse images at 15-min intervals obtained using the single-chamber system are shown. O_2_ was 21% and CO_2_ concentrations were changed as indicated in the panels. Cells were illuminated with white light at 64 µmol m^-2^ s^-1^. Time points are shown at the lower right of each panel. Scale bar = 50 μm. Four of these images are reproduced in Fig. 7a.

